# Local principal component regression, partial correlation, and inverse covariance identify direct connections in an unknown, fine-scaled, densely connected functional network

**DOI:** 10.64898/2026.12.05.771576

**Authors:** Debra Ann Dawson, Jack Lam, Amir Shmuel

**Affiliations:** McConnell Brain Imaging Centre, Montreal Neurological Institute; Department of Neurology and Neurosurgery; Departments of Physiology and Biomedical Engineering McGill University, Montréal, Québec, Canada

**Author notes:** Correspondence: Amir Shmuel, Ph.D. 3801 University Street, room NW109 Montreal, Quebec H3A 2B4, Canada.

## Abstract

Various models have been implemented to study functional brain networks. These models often utilize Blood Oxygenation Level Dependent functional Magnetic Resonance Imaging (BOLD fMRI) data. Here we aim to (1) evaluate the capacity of functional network modeling methods to identify *direct connections in a densely connected network of which the user has no prior knowledge*. In addition, we (2) introduce the novel concept of “Local Principal Component” regression and evaluate its impact on fine-scaled, densely connected network estimations. The choice of a statistical threshold is commonly arbitrary. Therefore, we (3) investigate to what extent statistical thresholds and connection density-based thresholds yield correct and stable direct connectivity predictions under a range of thresholds and different sample sizes.

To address these aims, we analyzed resting-state fMRI data from human areas V1, V2, V3. We approximated a LOCAL average signal using only the voxels in V1, V2, and V3. We compared the predicted direct connections to the direct connectivity between these areas reported in macaque monkey tracer injection studies.

Multivariate models, including Partial Correlation (PCorr) and Inverse Covariance (ICOV) differentiated between direct and indirect connections without LPC regression. LPC regression brought all network predictions closer to the ground-truth expected network. Correlation and Kappa, both bivariate models, were top performers following the LPC regression. To determine which of the models converges to the ground truth direct connectivity with increasing number of datasets, we applied the network models to a large number (220) of Human Connectome Project datasets. FullCorr, PartialCorr, Kappa, and ICOV performed well following LPC regression. Network predictions based on absolute statistical thresholding improved with increasing number of datasets, trending toward the ground truth network. In contrast, density-based network predictions did not improve when a large number of datasets was used. In addition, there is no way to determine the appropriate connection density in an unknown brain network.

For analysis of small, densely connected networks, we recommend regression of the Local Principal Component. Our results aid in selecting models and thresholding strategies for the identification of direct connections in small, densely connected networks.

## Introduction

Network analysis based on functional MRI (fMRI) of the brain examines how regions, distant or close, interact. The term “functional connectivity” (FC) refers to statistical dependence in time between spatially remote neurophysiological events (Friston et al., 1993). Computing functional connectivity measures associated with resting-state fMRI data, i.e. data obtained in the absence of a task (Biswal et al., 1995), is a popular choice for analyzing brain networks. This is a particularly interesting paradigm for connectivity analyses as resting state functional connectivity (RS-FC) is thought to reflect anatomical linkages (De Luca et al., 2006; Fox and Raichle, 2007; Koch et al., 2002; Quigley et al., 2003; van den Heuvel et al., 2009), although this reflection is not trivially identical (Honey et al. 2010). *In this study, we seek to identify computational models that are capable of extracting or approximating direct connections*.

The majority of functional connectivity analyses use Pearson Correlation in time as the metrics for testing the statistical dependence. However, measures other than Correlation can quantify a relationship in the temporal domain between neurophysiological events. A study by Smith et al. (2011) quantified “C-sensitivity” for 38 models using simulated neural network data in order to evaluate each model’s ability to predict the true simulated network. In this context, “C-sensitivity” is the proportion of a model’s true positive direct connections having interaction measures greater than the 95^th^ percentile of its false positive distribution. Dawson et al. (2013) further analyzed and tested 30 of these models using resting-state fMRI data from the human visual cortex and compared the functional connectivity results to known anatomical connections. Importantly, both Smith et al. (2011) and Dawson et al. (2013) determined which models could identify direct connections by means of a threshold generated using previous knowledge of the network of study. *In the current study, we evaluate the performance of functional connectivity modeling methods assuming that the models do not have access to prior information about the networks*.

One major goal in functional connectivity network analyses is eliminating false positive results while maximizing true positive results (Khalili-Mahani et al., 2013; Zalesky et al., 2012; Lindquist et al., 2012; Smith et al., 2011; Abou Elseoud et al., 2011; Drakesmith et al., 2015). The most common approach to addressing this concern is thresholding the connectivity measures. This, however, requires a careful choice of severity of the threshold, to minimize false positive results and maximize the true positive results (Langer et al., 2013; Dawson et al., 2013; Gerhard et al., 2013; Baria et al., 2013). Such choices cannot be insightfully made with no knowledge of the analyzed network. Therefore, in most cases the choice of the threshold is arbitrary. Often these thresholds are driven by the data themselves, selecting a percentage of the highest interaction measures (connection density-based thresholding), but once again, thresholds determined this way are largely arbitrary (for example, Fornito et al., 2010; van den Heuvel et al., 2017). As of yet, there are no good standards for setting a threshold without prior knowledge of the system of study (Smith et al., 2011; Dawson et al., 2013; Simpson et al., 2013; Garrison et al., 2015; Drakesmith et al., 2015). *Here we aim to evaluate the models in terms of their capacity to minimize false positive results and maximize true positive results, using common statistical significance thresholding.* In essence, we aim to identify models that show strong separability between true and false positives, and we test them in conditions where the ground truth is not known. We further evaluate the sensitivity of these models to the choice of threshold by varying the statistical threshold. In parallel, we evaluate the performance of connection density-based thresholds.

In more detail, here we aim to evaluate the performance of functional network modeling methods in identifying direct connections in a small, densely connected network by computing fMRI-based resting-state functional connectivity. We ask the question: Which of the tested models can identify correctly an expected network of fine-scaled anatomical connectivity with common statistical thresholding and with minimal sensitivity to the selected threshold? To address this question, we analyze fluctuations in spontaneous BOLD signal in the visual cortex of human subjects. We chose to evaluate the models in the visual cortex because of the wealth of knowledge we have in this system from monkey studies. Importantly, the human visual cortex compares very well to the monkey visual cortex, particularly in the functional properties of retinotopic visual areas V1, V2, and V3, imaged in this study (e.g. Sereno et al., 1995; Engel et al., 1997; Dumoulin and Wandell, 2008). We compare the connectivity results within our visual cortex network to the ground-truth thoroughly investigated connectivity of the monkey model, based on anatomical tracer injections in primate studies. The network we study is similar to that outlined in Dawson et al. (2013) within a quadrant of the visual cortex, i.e. a region in the visual cortex responding to a quadrant of the visual field (Figure 1). Within this network, we define direct connections we expect to exist, and connections we expect to not exist based on previous tracer injection studies in monkeys.

**Figure 1.**
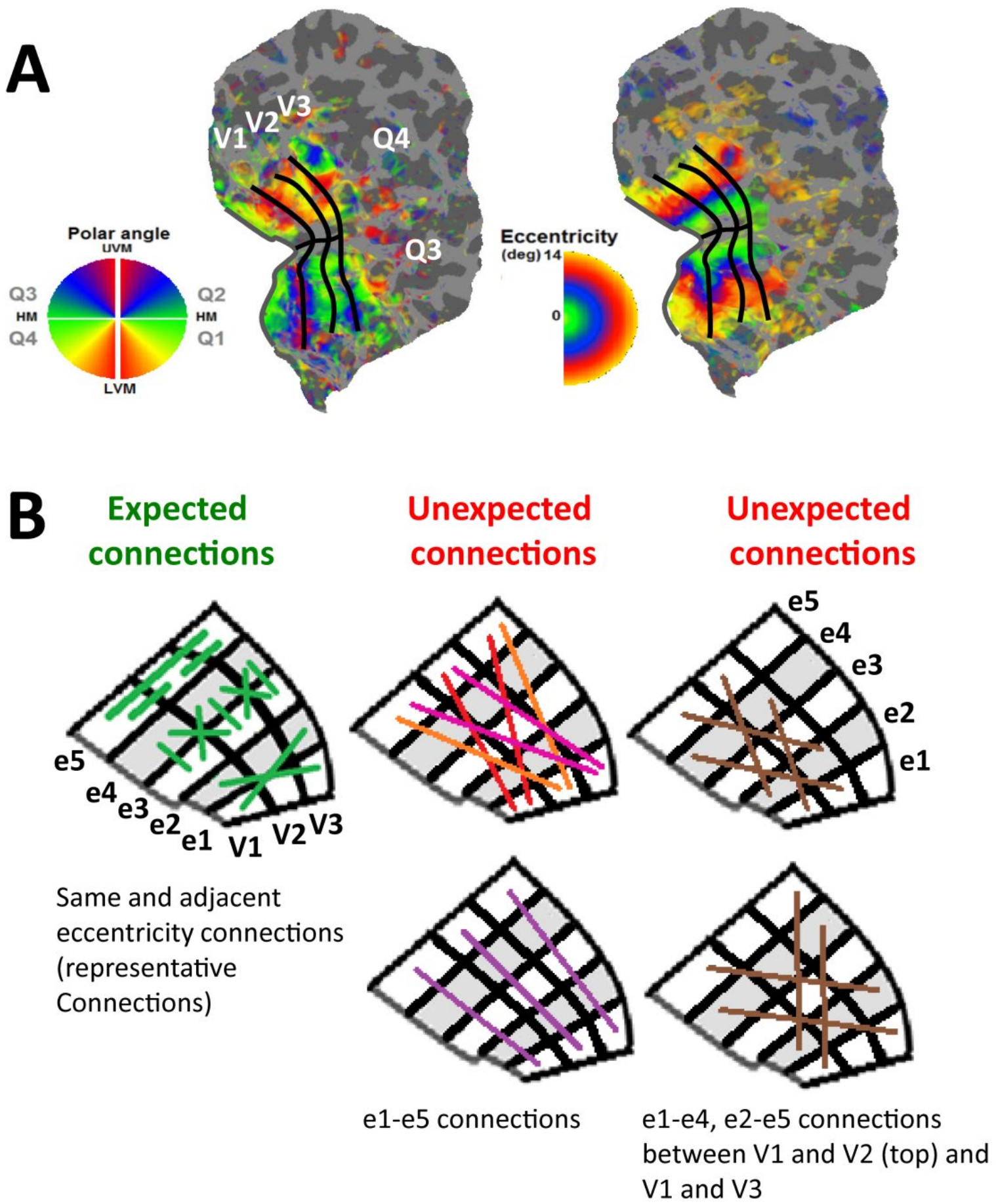
Retinotopy and connections tested for the network evaluations. A) On the left: the phase mapping of the functional response to a stimulus with changing polar angle. On the right: the response to a stimulus with changing eccentricity. Visual areas V1, V2, and V3 were defined by identifying the reversal of direction of polar angle phase progression along the surface maps perpendicular to the iso-eccentricity delineation. See the Methods section for details on the delineation of the ROIs. B) Connections between one quadrant’s ROIs tested for evaluations of network predictions. All expected and unexpected connections were set within a quadrant. The leftmost panel shows representatives of the expected connections as green lines (all eccentricities were tested; the green lines show only representative expected connections, for clarity of presentation). Connections determined as expected included connections between ROIs of the same eccentricity in 2 different visual areas and connections between adjacent eccentricity regions either within the same visual area or between visual areas. Connections determined as unexpected included connections between regions with distant eccentricities within an area or in 2 different areas. Connections between eccentricity bins e1-e5 (middle panels; represented in red, orange, pink, and purple lines), as well as between e1-e4 and e2-e5 between V1 and V2 or V1 and V3 (right side panels; represented in brown lines) were defined as unexpected connections. UVM=upper vertical meridian, HM=horizontal meridian, LVM=lower vertical meridian.

There has been a discussion on regressing or not regressing the global average signal in resting-state functional MRI (Murphy and Fox, 2017). Here we apply locally the method we previously proposed for use in whole brain resting-state fMRI. i.e. to regress the first principal component of resting fMRI (Carbonell et al., 2011). We limit our choice of “global signal” to the local network we are studying. Rather than referring to the “global average signal”, we will refer more accurately to the local average signal. We present a novel method: regression of the Local Principal Component (LPC – our model of the local average signal). The LPC is regressed from our Region of Interest (ROI) time-courses, and we evaluate the effect of this regression on the output of the methods we test.

In summary, we aim to 1) evaluate the capacity of functional network modeling methods to identify direct connectivity in a densely connected network of which the user has no prior knowledge; 2) introduce the “Local Principal Component” regression method and evaluate its impact on fine-scaled, densely connected network estimations; and 3) investigate to what extent statistical thresholds and connection density-based thresholds yield correct direct connectivity predictions under a range of thresholds and different sample sizes.

## Methods

This study applied new analyses to data from a previous article (Dawson et al., 2016), and to data from the Human Connectome Project (HCP). The preprocessing and ROI definition methods we applied to the two data sets are described below.

### Data acquisition and pre-processing

A detailed description of the methods pertaining to our data acquisition, preprocessing, and ROI definition can be found in (Dawson et al., 2016). Six healthy young adults (4 males and 2 females), normally sighted subjects participated in this study after giving written consent in accordance with the Code of Ethics of the World Medical Association (Declaration of Helsinki). Each subject was scanned in two sessions: one to obtain high-resolution anatomical images and fMRI for retinotopy and the other to obtain anatomical images and fMRI in the resting-state.

All data were acquired on a 3 Tesla Magnetom TIM Trio scanner (Siemens, Erlangen, Germany) using a phased array head coil with 32 channels. For resting-state functional MRI, we used Echo-planar imaging (EPI) to measure changes in BOLD signal. Resting-state functional MRI was obtained in 8 runs of 8.5 minutes each (68 minutes of data in total) from each of the subjects. Each run consisted of 256 contiguous whole-brain functional volumes [repetition time (TR) = 2000 ms; echo time (TE) = 30 ms; flip angle = 90°; 30 axial-oblique slices; matrix = 112 × 112; field of view (FOV) = 224 mm; acquisition voxel size = 2 × 2 × 2.2 mm].

Retinotopic mapping was pursued using part (the 20 posterior channels) of the same phased array head coil [repetition time (TR) = 2000 ms; echo time (TE) = 30 ms; flip angle = 90°; 28 axial-oblique slices; matrix = 128×128; field of view (FOV) = 263 mm; acquisition voxel size = 2.05×2.05×3 mm]. Figure 1 presents methodology related to the definition of ROIs and the network under investigation.

Resting-state data were preprocessed using the FSL’s FEAT software package (Jenkinson et al., 2012). To analyze data obtained in a steady state, we deleted the first three volumes. We performed motion correction, high-pass filtering (0.01 Hz), slice-time correction, and registration to the T1-weighted (MPRAGE) anatomical volume from the retinotopy session. A white matter (WM) mask and a cerebrospinal fluid (CSF) mask were outlined from the resting-state session’s anatomical volume using FSL’s FAST software package (Zhang et al., 2001). The masks were first eroded by one voxel, thresholded (80% tissue type probability), and registered to the preprocessed functional image. The average time course from each of the WM and CSF regions was regressed out of the functional image voxel time series.

### Regions of interest and networks of the visual cortex

To evaluate the models, we used a local visual network defined within a hemisphere subdivided into ventral and dorsal sections. Data were obtained from the two hemispheres of each subject, thus from 4 quadrants of the visual cortex (a quadrant comprises the cortical regions that respond to stimuli in one quadrant of the visual field).

To define the ROIs, we measured the subject-specific retinotopic response evoked by rotating wedge and expanding/contracting ring stimuli. Phase encoding analysis was pursued to define visual areas V1, V2 and V3 (Engel et al., 1994; Larsson and Heeger, 2006; Sereno et al., 1995). Quadrants were defined by separating the visual cortex into hemispheres, and then along the boundary between the dorsal and ventral regions, defined as the retinotopic horizontal meridian in V1. ROIs were subsections of visual areas V1, V2, and V3 within each quadrant of the visual cortex (total number of ROIs = 5 subsections × 3 areas × 4 quadrants = 60).

Misclassifying voxels belonging to one functional region into a neighboring region causes detrimental errors in FC analysis (Smith et al., 2011). To avoid this detrimental effect, we excluded from the analysis a 10° polar angle section from either side of the computed boundary between adjacent visual areas. We also excluded eccentricity values below 1.25° due to measurement bias near the edge of the stimulus range and irregular retinotopic mapping near the fovea (Wandell et al., 2007; Benson et al., 2014). Boundaries along the eccentricity dimension within each visual area delineated our fine-scaled ROIs as follows: 1.25° to 2.44°, 2.44° to 4.44°, 4.44° to 7.06°, 7.06° to 10.04°, and 10.04° to 14.00°. These boundaries were selected by computing the distribution of retinotopic eccentricities measured in all voxels and approximately equalizing the number of voxels included in each ROI across subjects. The eccentricity ranges of the regions are expected to increase as we move more peripherally due to the lower cortical magnification in peripheral representations of the visual field relative to foveal representations (Duncan and Boynton, 2003). We denote these five regions as e1, e2, e3, e4, and e5, respectively. ‘e1’ is an abbreviation for ‘eccentricity 1’, representing the cortical region that responds to stimuli most central in the visual field (with eccentricities in the range of 1.25° to 2.44°). ‘e5’ represents the region that responds to stimuli most peripheral in the visual field (10.04° to 14.00°). For analyzing this quadrant-based network, for each of the eight functional run from each of the six subjects, a 15×15 connectivity matrix was computed for each of the 4 quadrants (8×6×4=192 data sets total).

### Network modeling methods

In the current study, we do not evaluate methods that require as input a model of the anatomical connections, such as structural equation modeling (McIntosh and Gonzalez-Lima, 1991), and dynamical causal modeling (Friston et al., 2003). Here we aim to evaluate performance of functional network models in identifying direct connections between regions with no prior knowledge or hypotheses on the connectivity of the analyzed network.

The network models we study are a selection from those previously studied in Dawson et al. (2013) and Smith et al. (2011). We have chosen to carry on with only the 16 models which stood out as being more promising in identifying direct connections in our earlier fine-scaled network analysis (Dawson et al., 2013). The models we have selected are those that consistently achieved higher than 0.4 C-sensitivity (proportion of true positives having interaction measures of magnitude greater than the 95^th^ percentile of the false positive distribution). We tested the following models: Pearson’s linear correlation (FullCorr), Partial correlation (PartialCorr), Regularized Inverse covariance (ICOV, with the parameter of 5×10^-3; note for simplicity in notation, this method will be denoted as “ICOV_5”), Mutual Information (MI), Coherence (Wavelet Coherence, CohA; normalized cross-spectral density, CohB), Generalized Synchronization (GenSynch) measures (three measures, including H, N, and S, each tested with lags of 1 and 2 fMRI volumes), Patel’s Kappa (also with the data binarized with a threshold of 0.75), and the Bayesian networks (BayesNet) “Peter and Clark” (PC) and “Greedy Equivalence Search” (GES) models. These models are briefly explained in Dawson et al. (2013). Of the models with 0.4 C-sensitivity or greater in Dawson et al. (2013), we have chosen to exclude FullCorr1/2 (correlation performed on the ROI mean times-series after bandpass filtering such that only the bottom half of the frequency range is utilized) as well as ICOV_100. We excluded FullCorr1/2 because it showed no meaningful difference of correlation analyses using the unfiltered time-series. We excluded ICOV_100 because it consistently performed worse than ICOV_5.

### Statistical approach

The set of interaction measures from each model (in separate analyses) for all pairs of ROIs were calculated and submitted to a mixed effects (repeated measures) General Linear Model (GLM) obtained from the SurfStat matlab toolbox (see website for the model details: http://www.math.mcgill.ca/keith/surfstat/#mixed). Fisher’s Z transform was applied to measures where appropriate (Correlation, PartialCorr, ICOV, Kappa, Kappa075) prior to statistical testing. To determine whether 2 ROIs were functionally connected, the interaction measures were compared to zero. The mixed effects GLM does not assume that all observations are independent with equal variances. The *SurfStatLinMod* function was used to compute the model, and then the *SurfStatT* function computed a t-statistics for the contrast of interest (in our case, the contrast between real coefficients and zero, 2-tailed t-test). Finally, the GLM’s t-statistic was used to obtain a p-value. Using a maximum acceptable false positive rate (FPR) of 0.05, p-values were assessed for significance after identifying the False Discovery Rate (FDR) p-value threshold (Bejamini and Hochberg, 1995). The FDR p-value threshold was based on the set of p-values resulting from the computed contrasts and was thus different for each of the models. These FDR corrected thresholds (p1) are presented in the sub-titles of the individual plots of Figures 4, 5, 8, and 9.

**Figure 4.**
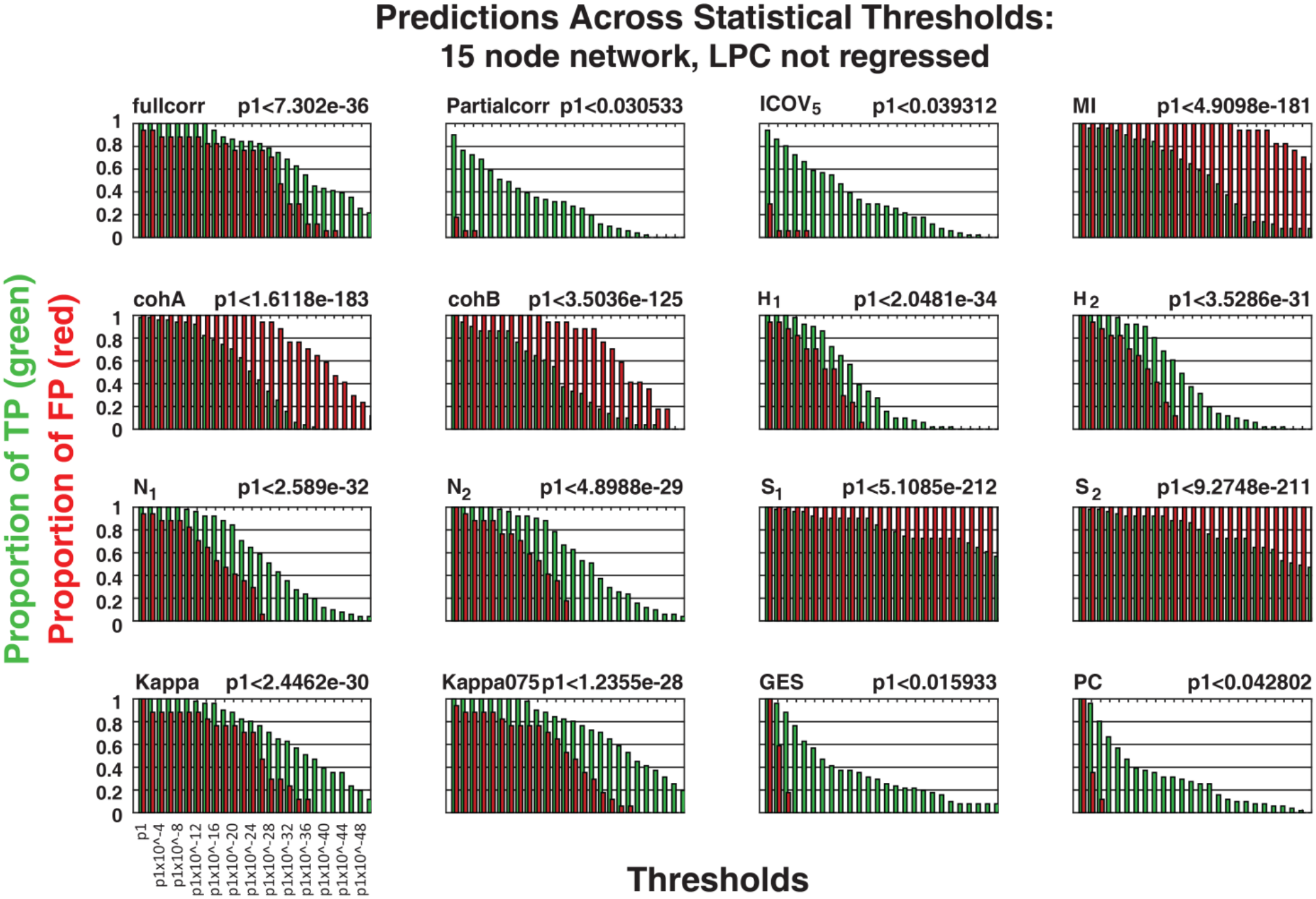
Proportions of true and false positive connections found for each of the models tested at various statistical significance thresholds with no LPC regression. The results were obtained for the 15-node network within the quadrant. There are 51 expected connections tested for and 17 unexpected connections. Green and red bars represent the true positive (TP) and the false positive (FP) predictions, respectively. The p-value thresholds along the horizontal axis begin at the FDR p-value threshold (max FPR of 0.05) indicated in the title above each plot (‘p1’). The p-value thresholds become progressively smaller by a multiplication factor of 10^-4 at each step (up to a minimum of 10^-48). For example, Partial Correlation’s labels along the horizontal axis would read 0.03, 0.03x10^-4, 0.03x10^-8, 0.03x10^-12, 0.03x10^-8, …, 0.03x10^-48.

In setting the criteria for which connections were included in our network predictions, we only considered the connections that had a positive mean interaction value. The negative functional connectivity output by the models may contain insightful information. However, in a local, fine-scaled network we expect the overall direct connectivity – which we are interested in – to be positive. There is also concern in the field around possible spurious anti-correlations being induced with a Global Signal regression.

### Statistics-based thresholds and connection density-based thresholds

FC studies use a variety of thresholding methods and levels, however, there are two main categories of commonly used thresholds. The first category comprises thresholds based on statistical hypothesis testing, and the second category includes proportional – or connection density-based – thresholds. For both types of thresholds, the cutoff is usually defined arbitrarily. Connection-density-based thresholds may lead to more stable results when comparing brain network global and node-level measures across various thresholds (van den Heuvel et al., 2017). In our study, to evaluate the performance of the different models, we applied both statistical thresholds and connection density-based thresholds. We present a range of statistical thresholds, with p-values beginning at the FDR p-value associated with a maximum FPR of 0.05, i.e. p1, and then p1×10^-2, p1×10^-4… p1×10^-50 (Figures 4, 5, 8, and 9). We retain all connections with interaction measures with p-value smaller than the defined threshold. We also present a range of density-based thresholds, starting with a connection density of 100% (i.e., all connections are included), then repeatedly decreasing the threshold by 4% until we reach a 0% network density (Figures 6, 7, 10, and 11). For applying density-based thresholds, we rank all connections according to their interaction measures and retain all connections with interaction measures greater than that associated with the defined connection density threshold.

**Fig. 6.**
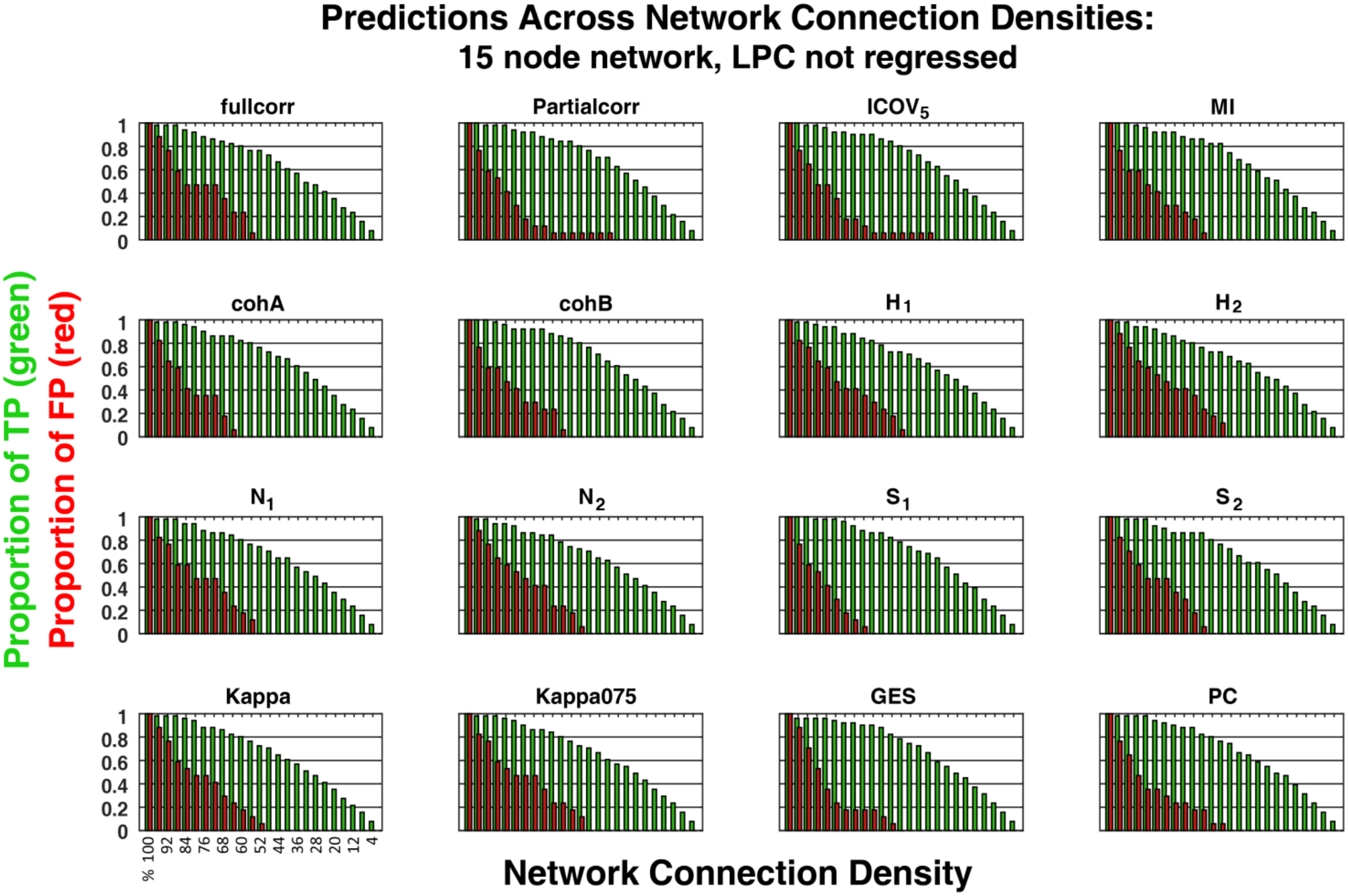
Proportion of true and false positive connections identified by each of the models tested at various network connection densities with no LPC regression. There are 51 expected connections tested for and 17 unexpected connections. Green and red bars represent the true positive (TP) and the false positive (FP) predictions, respectively. The network connection densities along the horizontal axis begin at 100% and decrease by 4% steps until reaching 0%.

### Evaluating the performance of network modeling methods – expected and unexpected connections

Once the complete set of connections within a quadrant was assessed for significance, we focused on the set of connections on which we have expectations based on our knowledge of the anatomical connectivity in the monkey visual cortex (Figure 1B). The early visual cortex is densely connected, with forward projections from V1 to V2 and V3, and likewise from V2 to V3, but also feedback projections between each of these areas (Felleman and Van Essen, 1991; Salin and Bullier, 1995). Salin and Bullier (1995) provide a review of tracer injections studies of the visual cortex. Interareal connections between lower visual areas are specific to similar eccentricities (Salin and Bullier, 1995; Shmuel et al., 2005; Heinzle et al., 2011). This finding is utilized in our set of expected connections (Figure 1). We also expect intrinsic, or horizontal connections within a visual area. The length of such connections is expected to be on the order of 1 mm to 8 mm. More precise length estimates have been identified as 2.5 mm or less in V1 and approx. 5 mm in V2 in the macaque brain (Amir et al., 1993; Markov et al., 2011). Amir et al. (1993) also found that the length of horizontal connections increases along the hierarchy of visual areas, such that the length observed in V1 would be the shortest, followed by V2, then V3. In the human brain, we expect the length of connections to be approximately double those found in the macaque brain. Adams et al. (2007) reported that the cycle of ocular dominance columns in humans is approximately twice the length in the monkey. We assume that this approximate scaling factor applies to other features of visual organization. This means that we expect to see horizontal connections of approximately 5 mm in V1, 10 mm in V2, and up to 16 mm in V3.

The length of visual areas measured on the cortical manifold in humans is within the range of 45-60 mm (Tootell et al., 1998). Therefore, the average length of our 5 ROIs should be approximately 10 mm long. Given the scale of our ROIs and the scale of the intrinsic connections, we included connections between adjacent ROIs within a visual area in our set of expected connections. Salin and Bullier also comment on the divergence and convergence of connections between visual areas. For example, the data from paired injections in area V1 of macaque monkeys (Perkel et al., 1986) shows that the divergence of the feedback connections from V3 to V1 is on the order of 5-7 mm (comparable to 10-14 mm in humans). Therefore, we can expect that connections between visual areas exist not only for ROIs with identical eccentricities but also for ROIs with similar eccentricities.

These observations in monkey anatomical studies form the basis of our expectations for the connectivity in successful tested models of direct connectivity in humans using RS-fMRI. We call these our “expected” connections. From the same observations, we can also form a group of connections which we expect do not exist as direct neuronal linkages. These are connections between ROIs with distant eccentricities, which do not correspond retinotopically (i.e. regions which respond to stimuli in a different eccentricity region of the visual field), and we call them “unexpected connections”. The unexpected connections are those between regions that are separated by at least 2 eccentricity regions, representing a minimum of 20 mm along the cortex (Figure 1). The set of connections we selected represent conservative choices, with high confidence regarding their classification as expected or unexpected. We make no assumptions about any other connections which may be present within our defined network. These choices of expected and unexpected connections represent a reliable set of connections we use as a reference. For evaluating the performance of the models, we consider only the subset of network connections defined as our expected and unexpected connections. All predictions of other possible connections in the network are ignored. However, for the data analysis, we use all time-courses sampled from all ROIs. Therefore, any influence connections that do not belong to the set of expected or unexpected connections may be considered by the models in multivariate analysis. Note that while our ground truth connections for evaluating the performance of the models only include the set of expected and unexpected connections, we do present the complete matrices of functional connectivity measures of all potential connections, not only those included in the sets of expected and unexpected connections (Figure 3).

**Figure 3.**
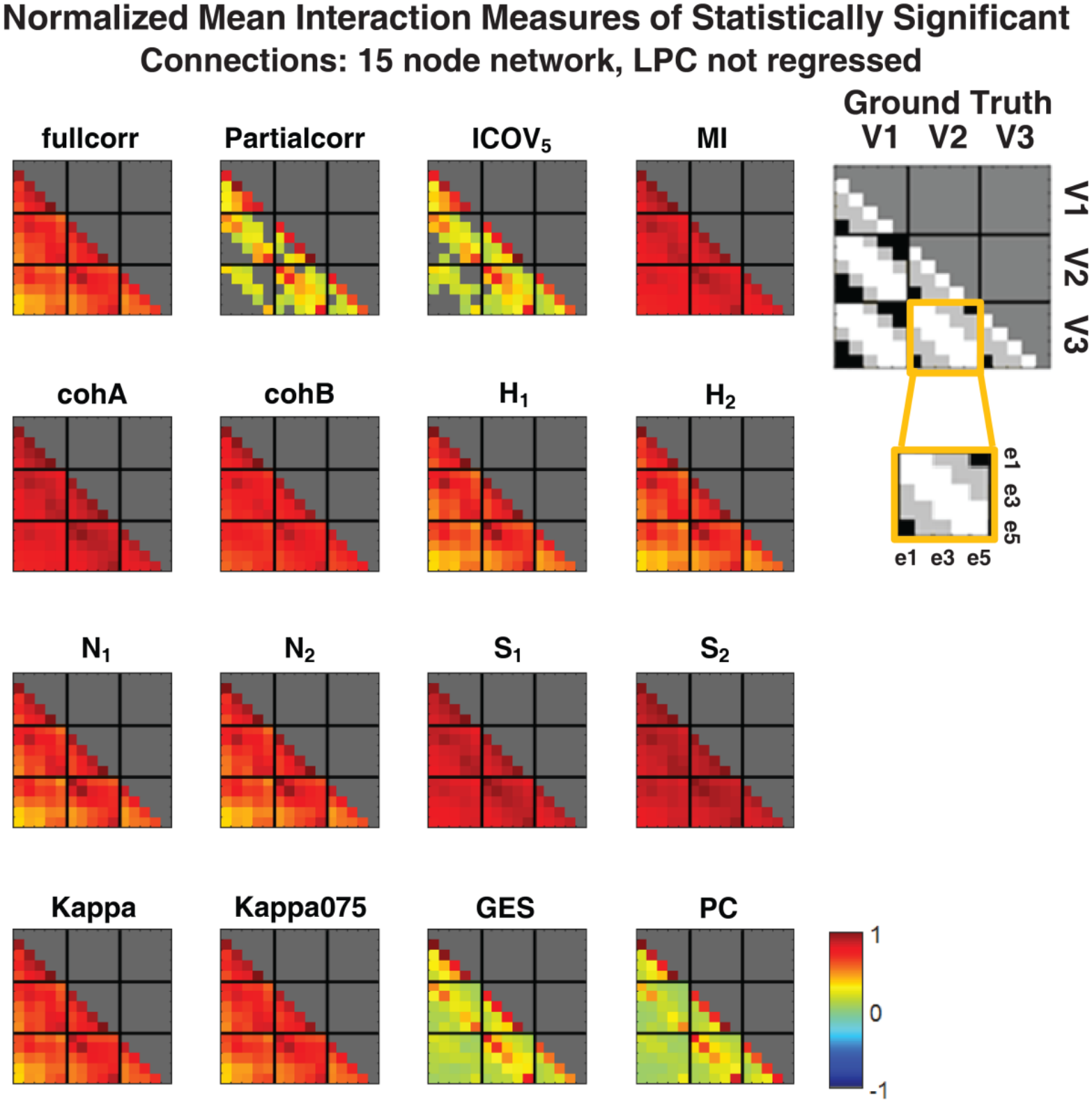
Normalized mean interaction measures of ROI pairs with statistically significant connectivity predicted by each model in the 15 node quadrant network with no LPC regression. Normalization was achieved by dividing all mean measures by the maximal value. The “Ground Truth” connectivity matrix in the upper right-hand corner has been constructed based on knowledge of the monkey visual cortex and includes the expected connections (white) and the unexpected connections (black) presented in Figure 1. Light gray squares in the ideal matrix are connections on which we placed no expectations. Dark grey squares above the diagonal are connections that were not tested. In the model matrices, colored squares represent connections that showed statistically significant mean interaction measure different than 0, whereas dark gray squares represent connections that did not show statistical significance. Statistical significance was tested against the FDR p-value threshold given a maximum FPR of 0.05.

Based on this set of expectations on the anatomical connectivity in the visual cortex, we assess the performance of the various models at identifying direct connections. There are 51 expected direct anatomical connections between ROIs within a single quadrant: between 2 ROIs from the same eccentricity bins but different visual areas (e.g., V1e1 and V3e1, or V1e4 and V2e4); and between ROIs from adjacent eccentricity bins, both from the same and different visual areas. We considered 17 connections expected not to exist as direct anatomical linkages: those between ROIs from the same or different visual areas that would connect the most central eccentricity (e1) and the most peripheral eccentricity (e5), as well as those from e1-e4 and e2-e5 between V1 and V2 and separately, V1 and V3. This definition of “expected” and “unexpected” connections is based on the ground-truth, thoroughly studied anatomy in the monkey visual cortex, as outlined above. It is possible that the e1-e4 and e2-e5 connections between V2 and V3 ROIs are also not directly connected. However, based on considerations of receptive field sizes, we preferred to remain conservative in our expectations; thus, they were not included in the set of unexpected connections. It has been shown that population receptive fields (pRFs) become progressively larger as we move from V1 to V2, and V2 to V3 (Harvey and Dumoulin, 2011). This trend has been noted in several studies (Smith et al., 2001; Dumoulin and Wandell, 2008; Kay et al., 2008; Amano et al., 2009; Winawer et al., 2010; Haak et al., 2013). It is likely that the mechanisms involve a larger sampling extent of V2 by V3 than the sampling extent of V1 by V2 (Harvey and Dumoulin, 2011; Haak et al., 2013). Therefore, we considered the connections e1-e4 and e2-e5 as unexpected only between pairs of areas that include V1 with its small receptive fields, i.e. V1-V2 and V1-V3.

In evaluating the performance of the models, we define the proportion of true positive connections (TP) as the number of identified expected connections divided by the overall number of expected connections. We also define the proportion of false positive connections (FP) as the number of unexpected connections that passed the significance threshold divided by the overall number of unexpected connections. The main measures we used to evaluate performance are the proportions of TPs and FPs. These proportions are assessed at a range of thresholds. The proportion of TPs is similar to the “C-sensitivity” introduced by Smith et al. (2011) and used in our previous paper (Dawson et al., 2013). However, there are some important differences. The key difference is that “C-sensitivity” relied on prior knowledge of the network, being defined as the proportion of true positive connections with greater magnitude than the 95^th^ percentile of the false positive distribution. Thus, C-sensitivity evaluated the separation or overlap between the distributions of true positive and false positive values. In contrast, in our current study, we do not use any prior knowledge of the network: we compare the interaction measures to 0 by standard statistical testing. Another difference is that C-sensitivity considered only one threshold. In contrast, our analysis aims to identify network modeling methods that perform well across a wide range of thresholds and remain stable across thresholds, again emphasizing performance without prior knowledge of the network.

For presenting a comparison between distributions of interaction measures having different scales across models in Figures 2 and 3, the mean interaction coefficients were normalized by dividing by the model’s maximum mean interaction value. This was done only for presentation purposes.

**Figure 2.**
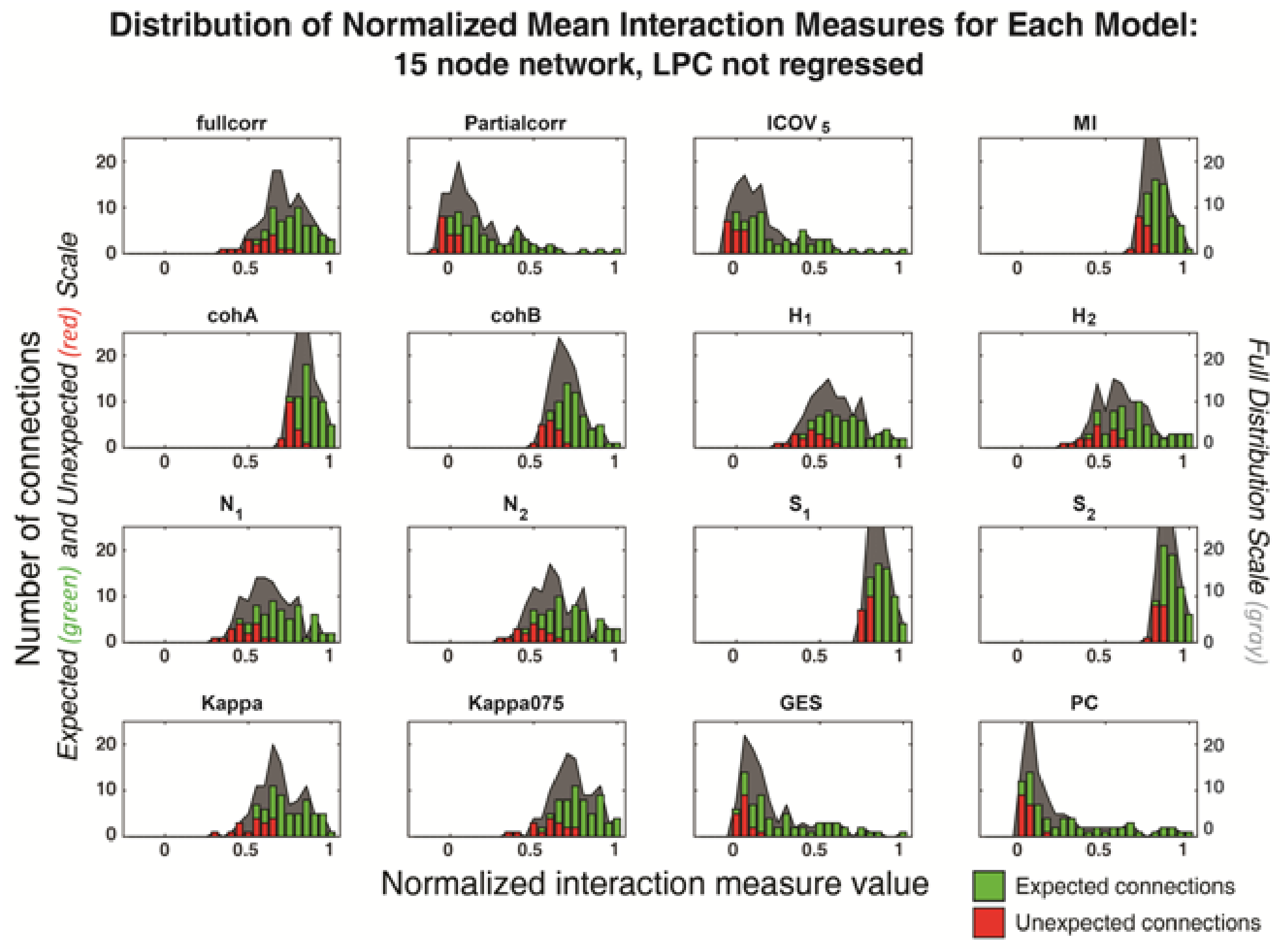
Normalized mean interaction measures obtained by each of the models for each of the connections tested within a quadrant, with no LPC regression. Normalization is done by dividing all measures by the maximal value, such that for each method the maximal value presented is 1. The gray plot reflects the complete distribution of mean interaction measures (over subjects, runs, and quadrants) of all computed connections ([15×15-15]/2=105). The vertical axis scale for gray plots is on the right-hand side of the panels. Green bars reflect the mean interaction measures associated with the 51 expected connections. Red bars reflect the mean interaction measures associated with the 17 unexpected connections. The vertical axis scale for the green and red bars is on the left-hand side of the panels. Note that all connections are presented, not only those showing statistical significance.

### Local Principal Component regression

A model’s performance may also be affected by the influence of the global signal (GS) on the data. The GS may completely or partially underlie observed relationships between regions of interest: the similarity in signal could potentially originate from large scale brain dynamics including fluctuations driven by respiratory and cardiac cycles (Fox et al., 2009) and neuronal activity (Schölvinck et al., 2010,). The influence of the GS can also distort a present relationship between two nodes given that input from other brain regions may boost the existing interaction/co-fluctuations.

For these reasons that regression of a GS is a step often taken in whole brain functional connectivity analyses (Carbonell et al., 2011; He et al., 2012; Carbonell et al., 2014). With GS regression, one strives to remove any fluctuations from the data that would be common to all brain regions and thus not contain any unique information about the connectivity between two specific regions of interest. Therefore, in addition to the analysis without GS regression, we also pursued the analysis following GS regression.

Importantly, when analyzing a fine-scaled and densely connected network without some kind of global normalization, the interaction values by some of the models – such as correlation – might be high positive value due the indirect network effects. Comparing the connectivity measures to zero for this type of model without a GS regression might miss the potential of the model. Given that the result of this regression is to reduce connectivity measures closer to zero, and the concern for spurious anticorrelations during such a regression, we have chosen to proceed with a two-tailed t-test, and then only consider the significant connections with a positive mean value (as in the case without GS regression). By regressing out a GS, we remove a large portion of co-fluctuations with amplitudes that may be higher than those of the network’s direct connections. Therefore, by regressing out a GS, we increase the likelihood that the observed relationships originate from local interactions of the pairs of considered nodes.

While typical GS approximations are made in the context of whole-brain analysis using information from all voxels in the brain or all grey matter voxels, we have chosen to regress out a local GS, obtained from only the voxels in V1, V2, and V3. We believe that our approximation of the GS is appropriate given the focus of our analyses. Areas outside of the lower visual areas are less retinotopic than those within. In addition, areas outside of the lower visual areas project to widespread regions in V1, V2, and V3 (Salin and Bullier, 1995). This leads to the expectation that global contributions of neuronal origin (and non-neuronal origin) can be captured across the voxels contained in V1, V2, and V3. Additionally, Yang et al. (2016) showed that contributions to the global signal are non-uniform, finding a spatial distribution of areas with variable contributions to the global signal. This supports the idea that a more appropriate “global signal” estimate in local networks should be computed with local information only.

The model of GS that we use on the local scale is that presented by Carbonell et al. (2011) for regressing out the first PC obtained from whole brain RS-fMRI. Specifically, we approximate the local GS fluctuations in our small network using the first principal component in a principal component decomposition of the spontaneous activity patterns in V1, V2, and V3.

We refer to this approximation as a “Local Principal Component” signal (LPC). As in our analysis with no global signal regression, following the GS regression we proceeded with two-tailed t-tests, and retained the significant connections with a positive mean value.

### Testing with a large sample size: Human Connectome Project data

Following this study with our own data, we pursued identical analyses using data from the Human Connectome Project (HCP) to investigate the effect of using a large sample size on the models’ performance. In this part of the study, we sought to achieve a power of approximately 95%; however, the sample size required to achieve this power is different for each model and analysis. As a result, we chose a sample size which provided approximately 95% or more power for most models and analyses. We have based our sample size calculations on a conservative algorithm for repeated measures studies published by Morgan and Case (2013).

We used the 5^th^ percentile of a model’s distribution of mean interaction magnitudes from the connections found to be statistically significant in our 6-subject study as the threshold at which we would like to see a difference from zero in the HCP study. To set the desired effect size, we used the complete set of statistically significant connections, and not only those from our set of expected connections. Thus, we did not utilize “prior knowledge” of the network. Instead, we used results from a pilot study. See below for our strategy of identifying boundaries between visual areas in the HCP analyses. Taking into consideration the sample size requirements from each model and each analysis adjusted for repeated measures, we have analyzed data from 220 subjects as a very conservative estimate of the number of subjects required. This is given the 4 runs of resting-state data available from subjects within the HCP database as repeated measures for each subject. The HCP subjects’ data comprised of 45% male and 55% female healthy young adults. The average age of participants was approximately 29. The subject pool consisted of healthy young adults. Subjects were randomly selected from those available in the pre-processed resting-state HCP database.

Since we did not have retinotopy scans for the HCP subjects, we delineated V1, V2, and V3 using the template (version 2.5) described by Benson et al. (2012, 2014). The template was produced by aligning aggregate retinotopy from a group of subjects to create a model of V1, V2, and V3 retinotopy based on surface topology in the visual cortex. For the HCP data analysis, we only present results from the 7 most promising models based on the analysis of our 6 subjects: FullCorr, PartialCorr, ICOV, Kappa, Kappa075, GES, and PC. The remainder of the data preparation and analyses were done as in the study with our six subjects’ data.

We present a full list of the analyses undertaken in this study in Table 1.

**Table 1.** The set of analyses we present.

| **Data set** | **Local 1<sup>st</sup> PC** |
|---|---|
| Our 6 subjects | LPC not regressed |
|  | LPC regressed |
| 220 HCP subjects | LPC not regressed |
|  | LPC regressed |

## Results

Throughout the results section, we examine how the tested models responded under the different conditions of each test. Items that vary across tests include abundance of data/sample size, “global signal” regression via the LPC regression, and thresholding approach (statistical hypothesis testing vs. density-based thrsholding). We note that MI, CohA, CohB, and the GenSynch models H, N, and S perform poorly at the task at hand in nearly all tests (except for connection-density-based analyses without LPC regression – see Figure 6), thus we do not report on them in detail. Their results are presented in the figures for interest.

### Functional Connectivity measures without LPC regression

Our benchmark reference analysis is that of the 15-node single quadrant network, without regression of the LPC. We will present this analysis in detail, and further analyses in less detail, highlighting the items that agree or differ from this benchmark analysis. Figure 2 shows the distribution of normalized mean interaction measures for each model. The complete distribution of interaction measures is represented in the background of each panel by the gray curve. In the foreground of each panel, we present the interaction measures for the expected (green) and unexpected (red) connections. Ideally, there should be little or no overlap between the expected and unexpected connection distributions. At first glance, most models do show relatively good separation between these two distributions, which is consistent with the results of Smith et al. (2011) and Dawson et al. (2013). The next item to consider is if this separation can be captured with common statistical hypothesis techniques, with no prior knowledge that can inform the choice of statistical threshold.

Figure 3 shows the normalized interaction measures computed for the 15 node networks predicted by each model without regressing the LPC, given an FDR p-value threshold associated with a maximum FPR of 0.05. The majority of models, including FullCorr, Kappa, GES, PC, MI, Coherence, and GenSynch models H, N, and S find that all ROIs within the nework are connected. The only models that weed out some of the indirect connectivity are PartialCorr and ICOV. Across these two models and two additional models – Bayesian networks GES and PC – we see a strong trend for higher connectivity measures between ROIs with similar eccentricities, along the diagonal in each subsection (smaller black square) of the matrices. This observed trend is consistent with our expectations (see “Grond Truth” in the upper right panel of Figure 3).

Within this Figure, we can see which connections *are* identified as significant although we *did not* expect them to be significant (i.e., FPs), and which connections *are not* found to be significant although we *did* expect them to be significant (i.e., missing TPs, or false negatives). In this 15-node network analysis with the LPC not regressed, for ICOV and Partialcorr (the only models to not predict all connections as significant) the FPs are mostly within visual area V1 e1-e5 connections, as well as one e1-e5 connection between V2 and V3. Missing TPs are V1-V3 adjacent eccentricity connections. Ideas regarding why these connections in particular may not agree with our ground truth expectations can be found in the Discussion.

Part of the interaction measures we estimated showed significant negative values, that we retained in Supplementary Figure 2. These negative connections are almost exclusively those we have classified as unexpected connections. In all analyses, the bulk of the negative connections comprises between area connections e1-e5, e1-e4, e2-e5, and some e2-e4 connections. The interpretation of negative connections is addressed in the Discussion.

For further examination of the performance of each model, Figure 4 presents the proportions of TPs (green; TPR or true positive rate) and proportions of FPs (red; FPR or false positive rate) associated with each model. We present these proportions across a range of statistical thresholds. In presenting the proportion of TP and FP across a range of thresholds we can assess the impact of the threshold on the network prediction, and also the stability of the network prediction across a range of thresholds. In general, PartialCorr and ICOV show good optimal network predictions around lenient p-value thresholds (near the FDR p-value threshold associated with a maximum FPR of 0.05, p1).

These plots (Figure 4) allow us to observe the stability of the TPR and FPR as the absolute p-value threshold is made more and more stringent. In these bar plots, the ideal outcome is high TPR, low FPR and only a slow change in TPR and FPR as we increase the strictness of the threshold. The stability of the TPR and FPR depends on the range of thresholds. The absolute thresholds we selected decrease exponentially. With decreasing threshold (i.e., increasing strictness), there is a trend of decreasing TPR and FPR across all models. We emphasize that one cannot evaluate the performance of a single model based on stability across thresholds because of the arbitrary nature of the incrementation between thresholds; however, we can compare the relative stabilities of the different models with the given incrementation.

The stability of network predictions across statistical thresholds is also evaluated in Table 2 (columns 5 and 6) where we present the mean TPR-FPR across a range of thresholds. These numbers are not meaningful in an absolute sense, however they are informative in a relative sense, allowing us to compare between models.

**Table 2:** Threshold levels of significant p-values necessary to maximize the proportion of True Positives minus the proportion of False Positives (TPR-FPR) for the 15-node network, ***LPC not regressed***. 2^nd^ column: the FDR corrected alpha = 0.05 threshold. 3^rd^ column: the optimal threshold. 4^th^ column: the optimal TPR-FPR, obtained with the optimal threshold. 5^th^ and 6^th^ columns: The stability of the network prediction is assessed by evaluating the mean TPR-FPR across a range of thresholds. 7^th^ column: the optimal connection density. 8^th^ column: TPR-FPR at the optimal density. 9^th^ columns: the proportion of all expected connections (i.e. TPR). The 10^th^ column presents the proportion of triangles predicted by each model at alpha=0.05, FDR corrected. 11^th^ column: the probability of retaining a triangle given the probability of predicting each individual connection in the triangle. A value close to 1 reflects minimal or no bias against triangle connectivity. Note that these values do not reflect the FP rate. Models which do not have a ∼100% FP rate are identified in bold.

| **Model name** | **p1:<br>FDR corrected α=0.05** | **Threshold <=0.05 such that TPR-FPR maximized** | **TPR-FPR with optimal absolute threshold** | **Mean TPR-FPR ± standard deviation over the range of [p1 to p1x10<sup>-20</sup>]** | **Mean TPR-FPR ± standard deviation over the range of [p1 to p1x10<sup>-50</sup>]** | **Density such that TPR-FPR maximized** | **TPR-FPR with optimal density** | **α=0.05 TPR:<br>All conn-ections** | **α=0.05 TPR:<br>Triangles** | **P(Triangle\|TPR)= [triangles ÷ (all conns)^3]** |
|---|---|---|---|---|---|---|---|---|---|---|
| **'Fullcorr'** | 7.30E-36 | p1 E-36 | 0.43 | 0.11 ±0.04 | 0.20 ±0.13 | 52 | 0.76 | 1.00 | 1.00 | 1.00 |
| **'Partialcorr'** | 3.05E-02 | p1 | 0.73 | 0.53 ±0.15 | 0.29 ±0.25 | 64 | 0.80 | **0.90** | **0.71** | **0.97** |
| **'ICOV_5'** | 3.93E-02 | p1 E-2 | 0.80 | 0.58 ±0.14 | 0.32 ±0.26 | 64 | 0.84 | **0.94** | **0.83** | **1.00** |
| **'MI'** | 4.91E-181 | p1 | 0.00 | -0.11 ±0.08 | -0.39 ±0.28 | 52 | 0.82 | 1.00 | 1.00 | 1.00 |
| **'CohA'** | 1.61E-183 | p1 | -0.02 | -0.11 ±0.10 | -0.33 ±0.24 | 60 | 0.82 | 0.98 | 1.00 | 1.00 |
| **'CohB'** | 3.50E-125 | p1 | 0.00 | -0.18 ±0.12 | -0.29 ±0.21 | 56 | 0.84 | 1.00 | 1.00 | 1.00 |
| **'H_1'** | 2.05E-34 | p1 E-16 | 0.35 | 0.21 ±0.11 | 0.13 ±0.13 | 48 | 0.71 | 1.00 | 1.00 | 1.00 |
| **'H_2'** | 3.53E-31 | p1 E-22 | 0.49 | 0.25 ±0.16 | 0.18 ±0.16 | 48 | 0.69 | 1.00 | 1.00 | 1.00 |
| **'N_1'** | 2.59E-32 | p1 E-26 | 0.53 | 0.22 ±0.14 | 0.23 ±0.16 | 52 | 0.75 | 1.00 | 1.00 | 1.00 |
| **'N_2'** | 4.90E-29 | p1 E-26 | 0.63 | 0.20 ±0.14 | 0.25 ±0.18 | 48 | 0.71 | 1.00 | 1.00 | 1.00 |
| **'S_1'** | 5.11E-212 | p1 | 0.00 | -0.06 ±0.04 | -0.18 ±0.13 | 60 | 0.86 | 1.00 | 1.00 | 1.00 |
| **'S_2'** | 9.27E-211 | p1 | 0.00 | -0.06 ±0.04 | -0.21 ±0.17 | 56 | 0.80 | 1.00 | 1.00 | 1.00 |
| **'Kappa'** | 2.45E-30 | p1 E-38 | 0.47 | 0.12 ±0.05 | 0.23 ±0.14 | 48 | 0.71 | 1.00 | 1.00 | 1.00 |
| **'Kappa075'** | 1.24E-28 | p1 E-32 | 0.53 | 0.16 ±0.06 | 0.29 ±0.15 | 48 | 0.71 | 1.00 | 1.00 | 1.00 |
| **‘GES’** | 1.59E-02 | p1 E-6 | 0.76 | 0.46 ±0.21 | 0.29 ±0.21 | 52 | 0.78 | 1.00 | 1.00 | 1.00 |
| **‘PC’** | 4.28E-02 | p1 E-4 | 0.69 | 0.43 ±0.20 | 0.25 ±0.21 | 48 | 0.75 | 1.00 | 1.00 | 1.00 |

**Good performance**
**Poor performance**

We present results from two threshold ranges, first from p1 to p1×10^-20, and then the entire range of thresholds tested, p1 to p1×10^-50. This mean TPR-FPR value can be viewed as an Area Under the Curve (AUC) type of measure, which represents the stability of the TPR-FPR measure over the range of thresholds. The larger the value, the higher the TPR-FPR value over a long range, and thus a better and more stable network prediction. A perfect network prediction would have a TPR-FPR of 1 (100% TPs, 0 FPs). Good models are highlighted in green in the table. For the 15-node network with LPC not regressed, ICOV performed best with mean TPR-FPR 0.58 (from p1 to p1×10^-20). PartialCorr trailed slightly behind with mean TPR-FPR of 0.53.

### Triangle Connectivity

We have also considered the feature of triangle connectivity within the network. This is an important consideration due to concerns that regression models such as partial correlation and ICOV might eliminate triangles (Schmittmann et al., 2014). The elimination of triangle-connectivity is in some cases a positive feature of these models in densely connected networks, resulting in the elimination of indirect connections from the network prediction. However, if there are indeed true direct connections in a triangle configuration, we wish to retain these connections in our network prediction. There are 48 triangles in the set of expected connections we have defined (for example: V1e1-V1e2-V2e1-V1e1). We have examined the proportion of the total number of triangles that each model predicted at the FDR p-value threshold associated with a maximum FPR of 0.05 (results presented in Table 2; column 10). Alongside the proportion of triangles, we present the total proportion of predicted expected connections (TPR) for perspective (Table 2, column 9). Finally, we present the probability of obtaining a completed triangle (P(T)) given the probability of each of the individual connections (P(C)) within the triangle being present, P(T|C). This probability can be found in Table 2, column 11:

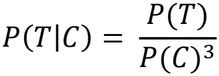

Given that with fewer predicted expected connections there will necessarily be fewer triangles, the probability of a complete triangle depends on the TPR. The closer this conditional probability is to 1, the less biased the model is toward eliminating triangles. Our findings show that there is no large bias observed in any of the models in terms of the elimination of triangles. The conditional probability is always (across all tests) over 88% for PartialCorr and ICOV, and is always over 94% for FullCorr, Kappa, and Kappa075. For example, in Table 2 for the 15-node network without the LPC regressed, it is 97% for PartialCorr and 100% for ICOV. Given these findings, in conjunction with the observations from our other analyses, we conclude that in a fine-scaled, densely connected network such as in the early visual cortex, regression models do not necessarily show a strong bias against triangle connectivity.

### Functional Connectivity measures following LPC regression

Given that some of the models we tested found positive connectivity for nearly all pairs of nodes — liekly due to indirect connection, we examined if these models would fare better with the regression of the LPC. We expected that the LPC would reflect common fluctuations originating from network effects within the network of study as well as spatially wide common input from outside of the network. Therefore, regressing the LPC will leave only connectivity that is more direct between specific nodes. Figure 5 shows that this is indeed the case in our 15-node network (compare Figure 5 to Figure 4). FullCorr, Kappa, and Kappa075 show significant improvements following the regression of the LPC, with high proportions of TPs and only a few or no FPs. PartialCorr and ICOV still perform well and have fewer FPs following the regression of the LPC, but there are more missed TPs as well, though this is not a drastic effect.

**Figure 5.**
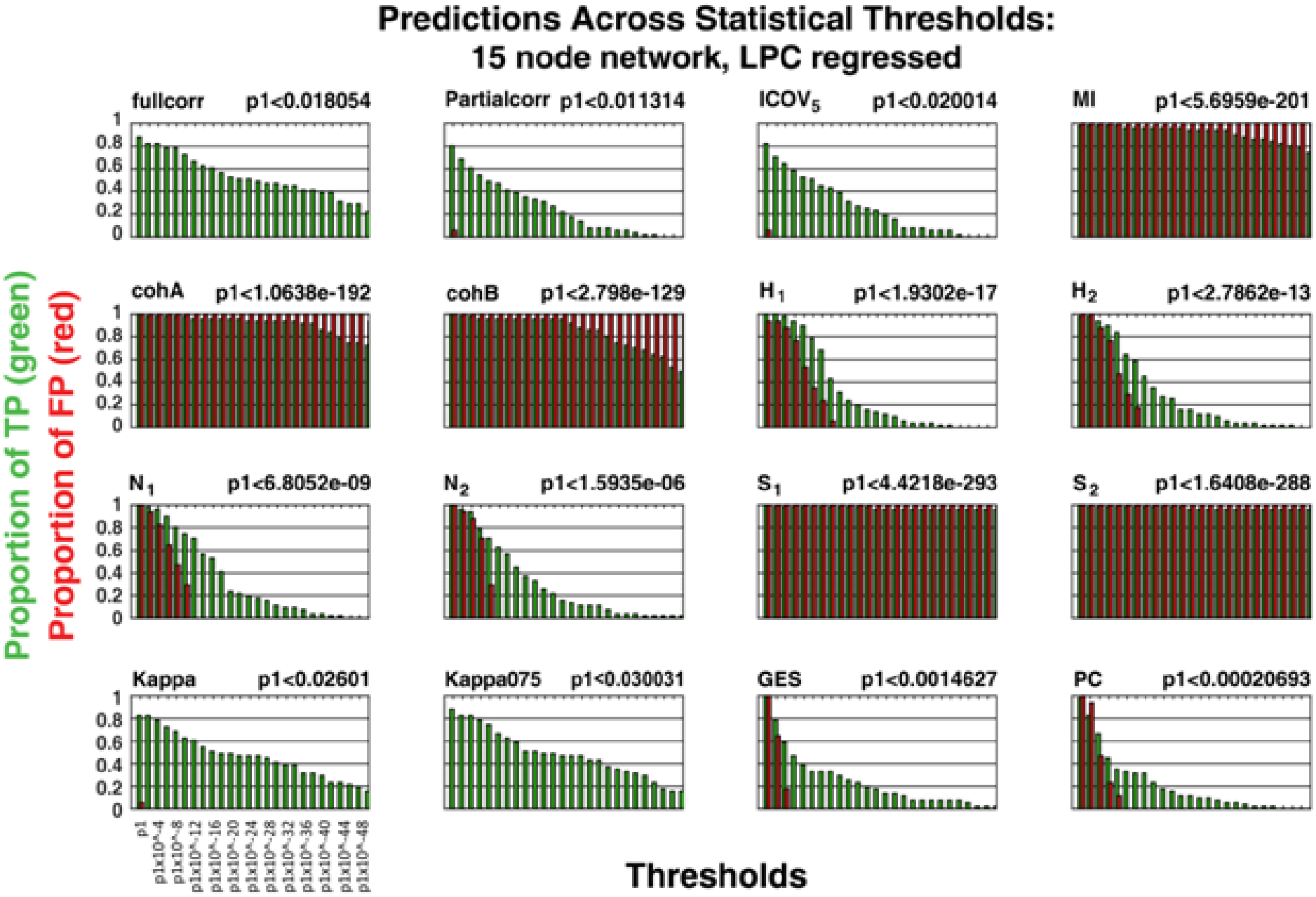
Proportion of true and false positive connections found for each of the models tested at various statistical significance thresholds, following LPC regression. The results shown here were obtained for the 15-node network within the quadrant. The p-value thresholds along the horizontal axis begin at the FDR p-value threshold (max FPR of 0.05) indicated in the title above each plot (‘p1’). The threshold p-values become progressively smaller by a multiplication factor of 10^-2 at each step, as described for Figure 4. The format of presentation is as in Figure 4.

Since there are either nearly no FPs (using FullCorr, PartialCorr, ICOV, Kappa, Kappa075, GES and PC) or a high proportion of FPs (using CohA, CohB, MI, S1, and S2), no trends were observed regarding which FPs were found. As in the analysis without LPC regression, the TPs that were missing include V1-V3 adjacent eccentricity connections, and some V1-V3 same eccentricity connections. Here, the missing TPs also include V1-V2 adjacent eccentricity connections for ICOV and PartialCorr (see Supplementary Figure 2). Regarding triangles, once again we observe no strong bias against triangle connectivity in our multivariate methods (PartialCorr, ICOV, GES and PC; conditional probability of triangle predictions 88-100%), although good bivariate models (FullCorr and Kappa/Kappa075) have an even better triangle retention rate following the LPC regression (conditional probability of triangle predictions 94-100%; see Table 3, column 11).

**Table 3.** Threshold levels of significant p-values necessary to maximize the proportion of True Positives minus the proportion of False Positives (TPR-FPR) for the 15-node network following ***LPC regression***. The format of presentation is identical to the format used for presenting Table 2.

| **Model name** | **p1:<br>FDR corrected α=0.05** | **Threshold <=0.05 such that TPR-FPR maximized** | **TPR-FPR with optimal absolute threshold** | **Mean TPR-FPR ± standard deviation over the range of [p1 to p1x10<sup>-20</sup>]** | **Mean TPR-FPR ± standard deviation over the range of [p1 to p1x10<sup>-50</sup>]** | **Density such that TPR-FPR maximized** | **TPR-FPR with optimal density** | **α=0.05 TPR:<br>All conn-ections** | **α=0.05 TPR:<br>Triangles** | **P(Triangle\| TPR)= [triangles ÷ (all conns)^3]** |
|---|---|---|---|---|---|---|---|---|---|---|
| **'Fullcorr'** | 1.81E-02 | p1 | 0.88 | 0.71 ±0.12 | 0.53 ±0.18 | 76 | 0.90 | **0.88** | **0.65** | **0.94** |
| **'Partialcorr'** | 1.13E-02 | p1 | 0.75 | 0.49 ±0.15 | 0.25 ±0.23 | 72 | 0.86 | **0.80** | **0.46** | **0.88** |
| **'ICOV_5'** | 2.00E-02 | p1 | 0.76 | 0.51 ±0.16 | 0.26 ±0.24 | 68 | 0.84 | **0.82** | **0.50** | **0.90** |
| **'MI'** | 5.70E-201 | p1 | -0.02 | -0.03 ±0.01 | -0.08 ±0.07 | 32 | 0.61 | 0.98 | 1.00 | 1.00 |
| **'CohA'** | 1.06E-192 | p1 | 0.00 | -0.03 ±0.01 | -0.08 ±0.08 | 28 | 0.51 | 1.00 | 1.00 | 1.00 |
| **'CohB'** | 2.80E-129 | p1 | 0.00 | -0.03 ±0.01 | -0.15 ±0.15 | 32 | 0.61 | 1.00 | 1.00 | 1.00 |
| **'H_1'** | 1.93E-17 | p1 E-12 | 0.45 | 0.25 ±0.15 | 0.13 ±0.14 | 32 | 0.51 | 1.00 | 1.00 | 1.00 |
| **'H_2'** | 2.79E-13 | p1 E-14 | 0.45 | 0.24 ±0.17 | 0.14 ±0.15 | 32 | 0.59 | 0.98 | 1.00 | 1.00 |
| **'N_1'** | 6.81E-09 | p1 E-12 | 0.71 | 0.33 ±0.22 | 0.19 ±0.20 | 40 | 0.59 | 1.00 | 1.00 | 1.00 |
| **'N_2'** | 1.59E-06 | p1 E-10 | 0.63 | 0.29 ±0.22 | 0.17 ±0.18 | 32 | 0.59 | 1.00 | 1.00 | 1.00 |
| **'S_1'** | 4.42E-293 | p1 | 0.00 | -0.02 ±0.01 | -0.01 ±0.01 | 40 | 0.73 | 1.00 | 1.00 | 1.00 |
| **'S_2'** | 1.64E-288 | p1 | 0.00 | -0.02 ±0.01 | -0.02 ±0.02 | 48 | 0.67 | 1.00 | 1.00 | 1.00 |
| **'Kappa'** | 2.60E-02 | p1 E-2 | 0.82 | 0.64 ±0.12 | 0.46 ±0.19 | 72 | 0.86 | **0.82** | **0.56** | **1.02** |
| **'Kappa075'** | 3.00E-02 | p1 | 0.88 | 0.68 ±0.14 | 0.48 ±0.21 | 76 | 0.90 | **0.88** | **0.65** | **0.94** |
| **‘GES’** | 1.46E-03 | p1 E-6 | 0.47 | 0.29 ±0.13 | 0.17 ±0.14 | 36 | 0.51 | 1.00 | 1.00 | 1.00 |
| **‘PC’** | 2.07E-04 | p1 E-10 | 0.33 | 0.19 ±0.14 | 0.11 ±0.12 | 36 | 0.61 | 0.98 | 1.00 | 1.00 |

**Good performance**
**Poor performance**

With LPC regression, GES and PC behaved somewhat differently than the other top models. They in fact see *more* FPs, and not much change in the proportion of TPs. This may be explained by the method of computing GES and PC interaction measures. The output of the GES and PC models are directed graphs. The models determine whether a connection is present in the graph and then decide if the connection is forward, backward, bidirectional, or undirected. For our purposes, we are interested in whether a connection is present, not in the direction of the connectivity. Given this, we ignore the directionality predicted by GES and PC and simply note the presence or absence of a connection. We obtain a connection strength via the method used in Smith et al. (2011) and Dawson et al. (2013) using the sensitivity parameters input into the models. For the other models, a shift to decrease connectivity measures would result in negative connectivity values which we have chosen to omit. For GES and PC, these “negative connections” would still be reflected by positive magnitudes. Thus, the increased proportion of FP for GES and PC following LPC regression is a reflection of spurious “anti-correlations”.

Following LPC regression, the majority of the negative connectivity measures were between area e1-e5, e1-e4, e2-e5, and some e2-e4 connections (Suppl. Fig. 4); this trend is similar to the results with no LPC regression (Suppl. Fig. 3). In addition, two of the V1-V3 adjacent eccentricity connections show statistical significance with a negative mean following LPC regression. In general, more negative connections were present following LPC regression for PartialCorr, ICOV, FullCorr, and Kappa. Note that FullCorr and Kappa have only positive connections without LPC regression (Suppl. Fig. 4). See the Discussion for the interpretation of negative interaction measures.

The stability of the model predictions across statistical thresholds in the 15-node network with the LPC regressed is presented in Table 3, using the same format used for presenting Table 2. FullCorr showed the highest TPR-FPR values: 0.71 in the smaller range of thresholds (column 5) and 0.53 in the full range of thresholds (column 6). These are the highest measures of stability achieved in models with good performance across all tests using our data (including with and without LPC regression.

Overall, FullCorr, Kappa, Kappa075, PartialCorr, and ICOV performed very well with the LPC regressed, nearly always showing their best performance at the FDR p-value threshold. These results were better than without the LPC regressed. The best performances among all tests we undertook were from FullCorr and Kappa075 in the 15-node network with LPC regressed.

### Connection density-based thresholding

Selecting a threshold in FC analyses is not straightforward. This is particularly true in studies where one has no prior knowledge of the system. Therefore, we chose to focus our analyses on statistical testing at the FDR p-value threshold associated with a maximum FPR of 0.05, a typical standard in significance testing. We were interested, however, in evaluating the impact of threshold on the network prediction. In order to examine this, we have covered the 2 main strategies for thresholding connectivity measures: 1) statistical hypothesis testing and absolute thresholds, and 2) connection density-based thresholds, relative to the number of all possible connections in the network. Connection density-based results are presented in Figures 6 and 7. Across the thresholds tested, the density-based network predictions appeared relatively stable, the green bars often showing a stable plateau before dropping off as the threshold becomes increasingly strict. The top models in our statistical threshold analyses (FullCorr, PartialCorr, ICOV, Kappa, and Kappa075) also show a steep reduction in FP with decreasing density, resulting in network predictions with high TPs and low FPs at certain connection densities, especially when the LPC is regressed (Figure 7).

**Fig. 7.**
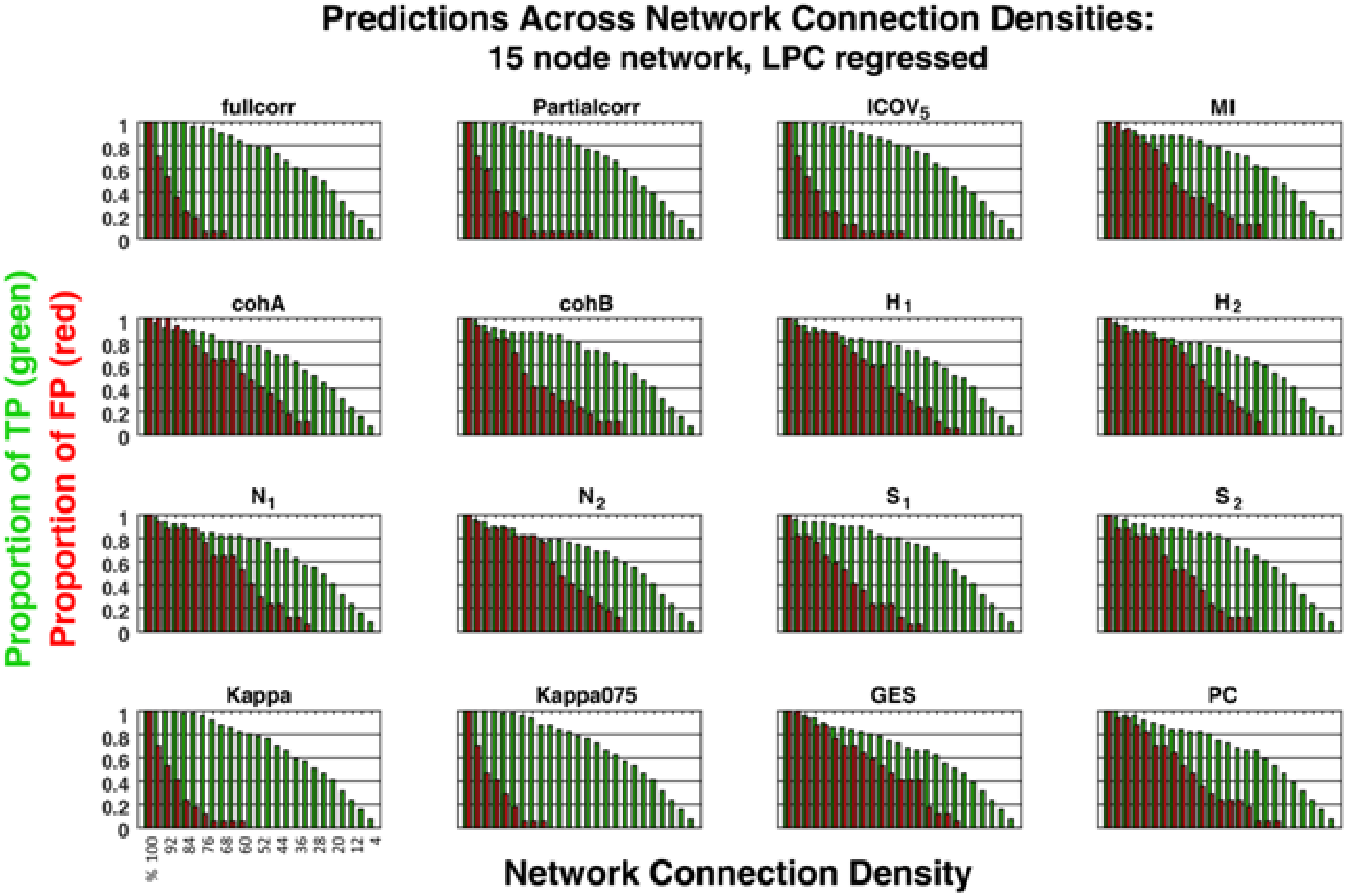
Proportion of true and false positive connections identified by each of the models tested at various network connection densities following LPC regression. The results shown here were obtained for the 15-node network within the quadrant. The format of the presentation is as in Figure 6.

Inspection of Figures 6 and 7 shows that the optimal performance achieved by each model is either much better (LPC not regressed – Figure 6), or slightly better (LPC regressed – Figure 7) than the optimal performance for absolute statistical thresholding (Figures 4 and 5 for LPC not regressed and LPC regressed, respectively). We quantify this performance using the TPR minus the FPR as we did with the statistical thresholding (see Tables 2 and 3, column 4: statistical thresholding, and column 8: density-based thresholding). For example, without LPC regression (Table 2), when statistical thresholding was applied, ICOV had a maximal TPR-FPR of 0.80 and a maximal TPR-FPR of 0.84 when density-based thresholding is applied. When the LPC was regressed (Table 3), ICOV’s TPR-FPR had a maximum of 0.51 with statistical thresholding compared to a maximum of 0.84 with density-based thresholding; FullCorr’s TPR-FPR (LPC regressed) changed from 0.71 to 0.90, an excellent result.

Looking more closely at the bivariate models, including FullCorr, Kappa, MI, CohA, CohB, and the GenSynch models (H, N, and S), the majority of these models were unusable with no LPC regression and statistical thresholding. However, they performed far better with density-based thresholding (compare Figures 4 and 5 to Figures 6 and 7). S1 was a top performer with density-based thresholding without LPC regression, achieving 0.86 TPR-FPR (Table 2, column 8) at its optimal density. Except for FullCorr and Kappa, these models performed well with density-based thresholding without LPC regression. FullCorr and Kappa achieved better results with LPC regression. Multivariate models PartialCorr and ICOV performed well in either case (LPC regressed or not) with density-based thresholding; however, they did show some subtle improvements in their performance when the LPC was regressed.

While the density-based thresholds can generate more accurate network predictions when compared to networks generated using absolute thresholds (at optimal density) the difficulty still remains that there is no way to decide on the “best”, or even a “good” threshold without prior knowledge of the system. The best density-based threshold is also not consistent across different tests such as no LPC regressions or following LPC regression. However, with absolute statistical thresholding, several models were often at or near their optimal performance at the FDR p-value threshold associated with a maximum FPR of 0.05. This is very useful as one does need to improve upon this threshold with arbitrarily decided strictness, especially in cases in which we do not have any information on the network. For example, in the 15-node network case with LPC regression and statistical hypothesis-based thresholding, FullCorr and Kappa both achieve 0.88 TPR-FPR (Table 3, column 4) with zero FPs. This result is comparable to the best density-based outcome (TPR-FPR=0.90), but at the convenient and conventional statistical significance level of 0.05 and without requiring any knowledge of the network. In contrast, density-based thresholding requires information on the optimal density specific to the network at hand, which in the majority of the cases is unknown.

### Analysis with a large sample size – Human Connectome Project data

Next, we test the effect of increasing the sample size on the performance of the different models. We use 220 subjects from the Human Connectome Project with the goal of achieving 95% or higher power in each analysis. Figures 8-11 show the results of the HCP analyses in the 15-node network. We present only FullCorr, Kappa, Kappa075, PartialCorr, ICOV, GES and PC as these models were most successful with our own small sample size data.

Figure 8 presents the results obtained without LPC regression, in a format similar to that used for presenting Figure 4. Compared to the results obtained with the small sample size (Fig. 4), using the large number of data sets increased the proportions of both TP and FP obtained by all models at any threshold level. The high proportion of FPs was likely the result of increased statistical significance due to more abundant data. The increase in FPR renders these models practically unusable. This includes both bivariate models (e.g., FullCorr and Kappa) and multivariate models (e.g., PartialCorr, ICOV and Bayes nets GES and PC). In contrast, with the LPC regressed (Figure 9), FullCorr, Kappa, Kappa075, PartialCorr and ICOV show very impressive results with nearly perfect network predictions at their FDR p-value threshold associated with a maximum FPR of 0.05. No FPs were found (except for a small number in Kappa075) and the proportion of TPs found was very high in all cases. The connectivity matrices for these 5 models resembled the inferred ground truth matrix remarkably well.

### Analysis with a large sample size: Triangle connectivity

**Fig. 8.**
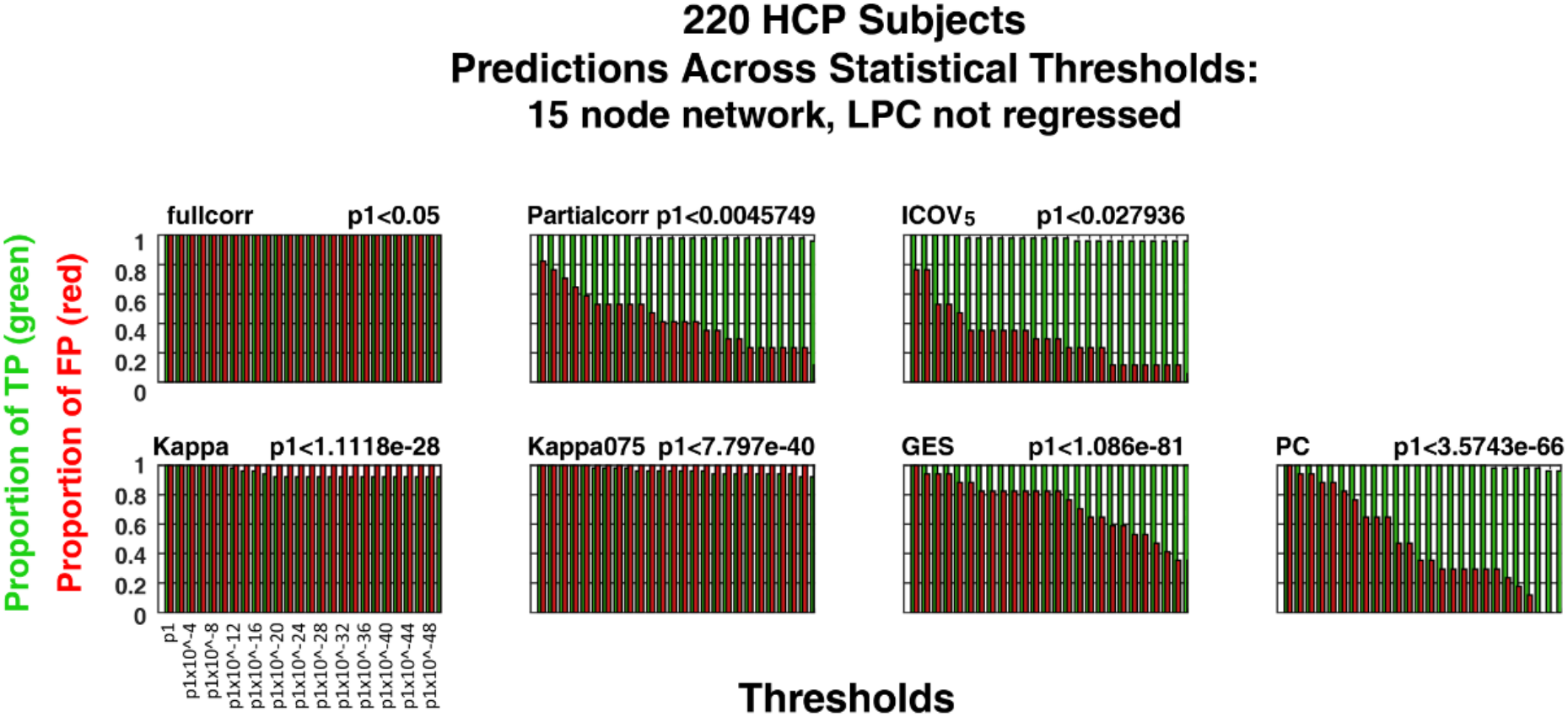
Proportion of true and false positive connections found for each of the models tested at various statistical significance thresholds with no LPC regression. **T**he data used were from 220 HCP subjects. The format of presentation is as in Figure 4.

**Fig. 9.**
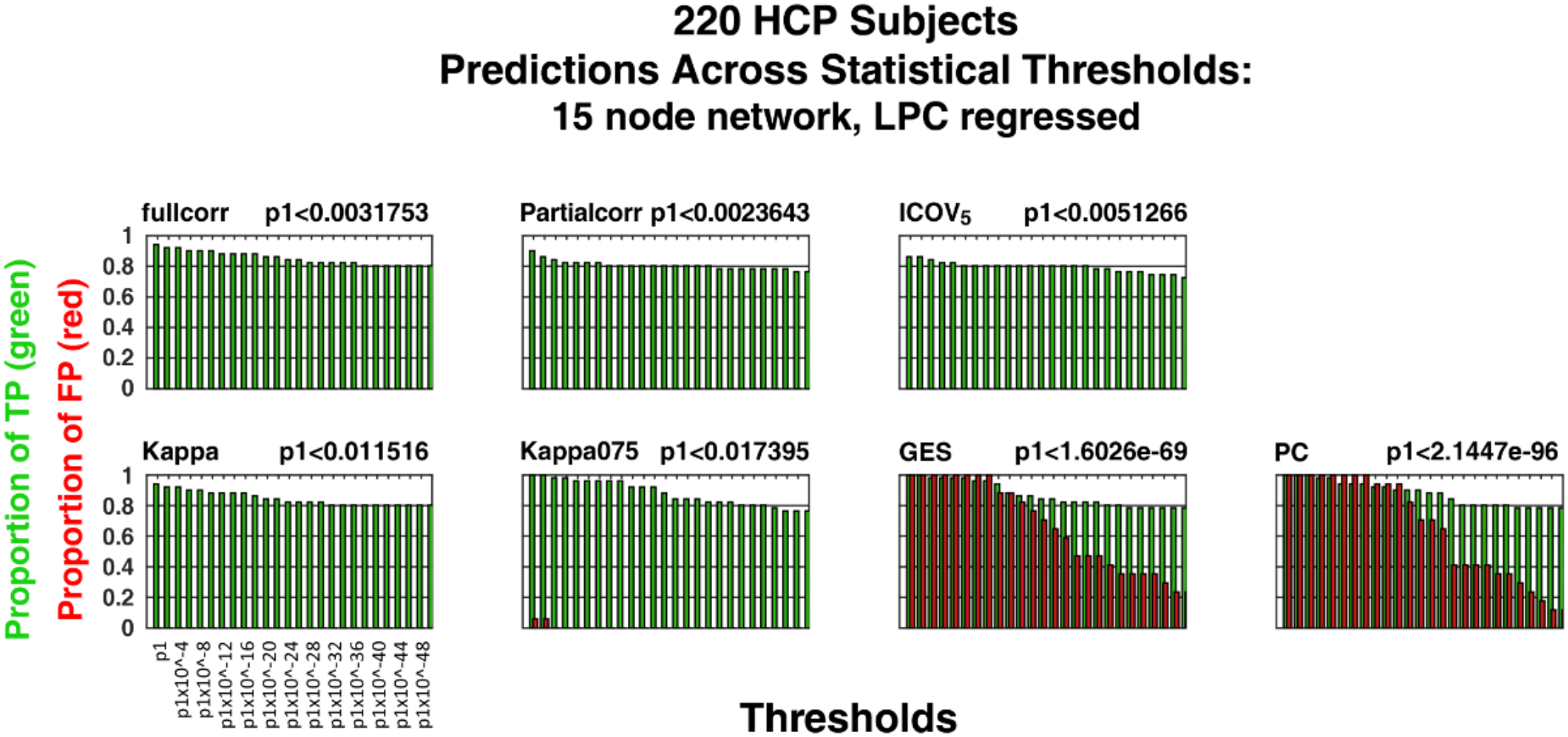
Proportion of true and false positive connections identified by each of the models tested at various statistical significance thresholds following regression of the LPC. The results shown here were obtained for the 15-node network within the quadrant using data from 220 HCP subjects. The format of presentation is as in Figure 4.

### Analysis with a large sample size: Density-based thresholding

We next present the results of our HCP 15-node analyses with density-based thresholding (Figures 10 and 11). Although the sample size was much larger, the results were largely the same as those found in the analogous analysis with our small-sample data. There were somewhat steeper drops in the FP distribution across thresholds and somewhat more stable TP distributions near the optimal network density. Recall that the highest TPR-FPR was 0.90 in the analyses with our data (FullCorr, LPC regressed). The results obtained with density-based thresholding following LPC regression (Fig. 11) were not qualitatively different than those obtained without LPC regression (Fig. 10). In summary, unlike the results obtained with statistical hypothesis testing following LPC regression (Fig. 9), density-based thresholding did not converge to reflecting the direct connectivity, even when the data sample size increases substantially.

**Fig. 10.**
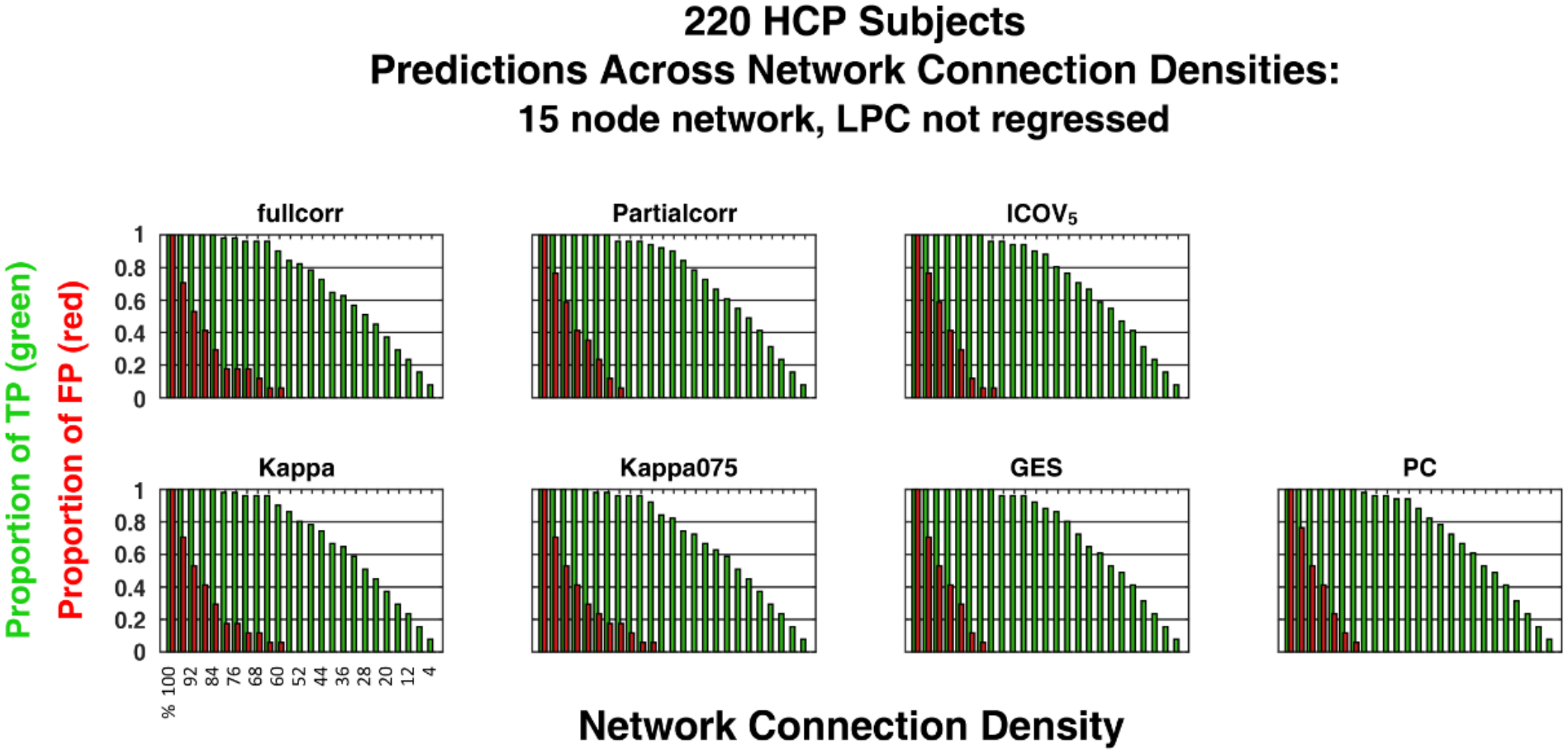
Proportion of true and false positive connections identified by each of the models tested at various *network connection densities* with no LPC regression. The data *were obtained from 220 HCP subjects*. The format of the presentation is as in Figure 6.

**Fig. 11.**
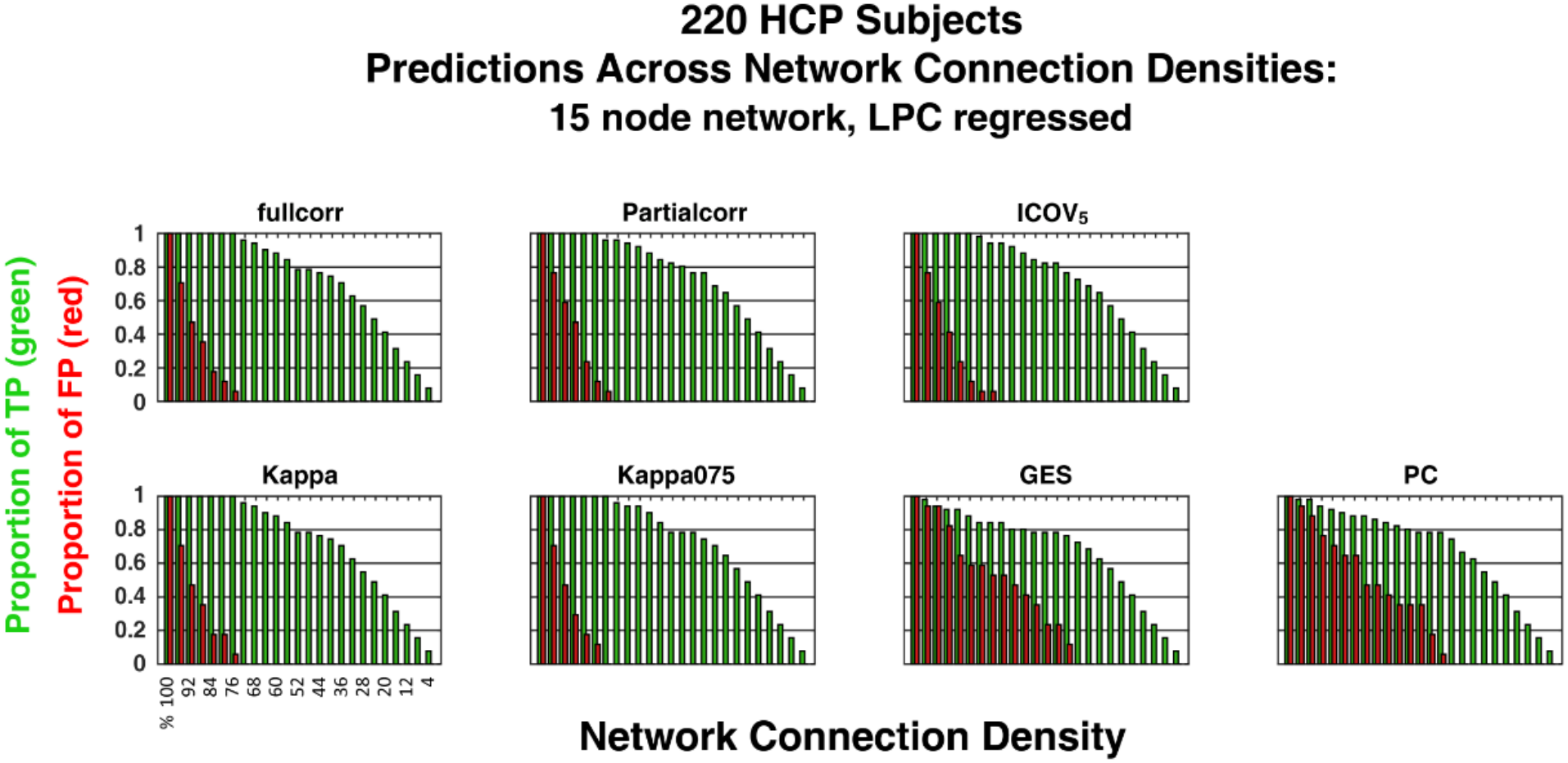
Proportion of true and false positive connections identified by each of the models tested at various network connection densities following LPC regression using data from 220 HCP subjects. The format of the presentation is as in Figure 6.

### Analysis with a large sample size: a random sampling of Human Connectome Project data for comparisons with our small-size data set

The results we obtained with the HCP data showed significant improvements relative to those obtained by our small sample data set. We next sought to test whether this difference was caused by the difference in the size of datasets, or possibly due to some other differences such as data quality or the use of the retinotopy template to define the ROIs rather than subject-specific retinotopy. To this end, we have conducted the same analyses using only 6 randomly selected HPC subjects (4 resting-state runs each), an equl number of subjects to that used in our small-size sample. Overall, the results obtained from the 6 random HCP subjects were comparable to those obtained with the 6 subjects we obtained data from. In some of the tests, for example FullCorr in the 15-node analysis with LPC regressed, the HCP data networks were somewhat less stable. This could possibly be due to the fact that there are more runs per subject in our data, allowing for slightly more convergence toward the “true” network. Given the similar results obtained in these two sets of analyses with 6 subjects, we concluded that the improvements we see in the results with 220 HCP subjects can indeed be attributed to the large sample size.

Therefeore, increasing the number of datasets leads to convergence of models such as FullCorr, Kappa, PartialCorr, and ICOV to the true network when statistical thresholding is used and the LPC is regressed. The same cannot be said on connection density-based thresholding.

## Discussion

What makes a good model? A good model should minimize false positive results, maximize true positive results, show invariance under variable parameters, be usable with reasonable amounts of data, and not require the user to provide abundant a priori details about the network of study. In the discussion sections below, we address these considerations and attempt to narrow in on successful models of direct connectivity from functional MRI data.

### Regions of interest and networks of the visual cortex a. Small, densely connected networks

We chose a fine-scaled, densely connected network for the following reasons. First, we have extensive knowledge of the homologous network in the monkey. Second, we believe that extending the methods of resting-state functional connectivity to fine-scale networks is the next challenge for utilization of this imaging modality. Such extension will substantially increase the information we can gain, both on functional/anatomical connectivity and on the pathophysiology of neurological diseases. Fine-scaled networks can be analyzed in a framework of hierarchical, multi-scale analysis of functional connectivity (Smith et al., 2013; Shams et al., 2015). Many groups prefer to analyze FC in a whole-brain analysis, either in a voxel-wise or ROI-based approach. In the interest of obtaining fine-scaled functional connectivity that is meaningful on the local scale, we have chosen to use small ROIs within only a small section of the cortex (early visual cortex). Moreover, we pursue this without including extraneous information from outside of the local network which could overpower the fine effects we observe locally. Lastly, we motivate our choice of network in the following way: If the models can differentiate between true and false positives in a challenging, small, densely connected network, they will likely also do so in less challenging, longer-range connectivity tests.

An assumption that we make in defining our inferred ground truth network is that the principles governing visuotopic anatomical connections within and between V1, V2, and V3 are similar in humans and macaque monkeys. There are a number of human fMRI studies (e.g. Sereno et al., 1995; Engel et al., 1997; Dumoulin and Wandell, 2008) that have shown a close resemblance between the functional retinotopy of these early visual areas in the human brain and the monkey brain. Topographical specificity has also been shown between these areas with resting-state functional connectivity (Heinzle et al., 2011). These findings strongly indicate that retinotopically specific anatomical connections exist between V1, V2, and V3 in the human brain, as they do in the monkey brain.

The early visual cortex is densely connected, with forward projections from V1 to V2 and V3, and likewise from V2 to V3, but also feedback projections between each of these areas (Felleman and Van Essen, 1991; Salin and Bullier, 1995). Inter areal connections between lower visual areas are specific to similar eccentricities (Salin and Bullier, 1995; Shmuel et al., 2005; Heinzle et al., 2011). This finding is the basis for our choice of expected and unexpected connections. In addition, we expect horizontal connections (i.e. within a visual area), on a scale of approximately 5-16 mm between adjacent eccentricity regions in our network (see methods for explanation). Moreover, the set of connections we selected represent conservative choices.

Since we preferred to be conservative, we did not include in our set of expected and unexpected connections any connections other than those outlined above within or between lower visual areas. These “other connections” include some inter-areal connections between regions with less similar eccentricities. While connections between certain ROIs from different quadrants or different hemispheres may exist, they are substantially weaker (Salin and Bullier, 1995; Saenz and Fine, 2010; Restani and Caleo, 2016), their spatial extent is variable and not fully clear, and they are not validated to the same level as within quadrant connections (Van Essen et al., 1982). Therefore, we excluded any between-quadrant or between-hemisphere connections from our set of expected and unexpected connections.

Given the existence of inter-areal connections, horizontal connections, and weak inter-hemispheric connections, one can easily see that the entirety of the early visual cortex would be in communication either through direct or indirect connections. This can certainly be said of connections between ROIs from the same quadrant. Therefore, this visual cortex-based network we used for our evaluations is a small, densely connected network. We chose this network in order to challenge the models to differentiate between direct and indirect connectivity, with the goal of identifying only direct connectivity from RS-FC, which may be a good approximation of the underlying anatomy (De Luca et al., 2006; Fox and Raichle, 2007; Koch et al., 2002; Quigley et al., 2003; van den Heuvel et al., 2009).

### Network modeling methods: multivariate and bivariate models

We hypothesized that multivariate models, which take into account the data from all regions within the network when assessing RS-FC, would be more successful at approximating direct, anatomical connections than bivariate models (Smith at al., 2011; Dawson et al., 2013). This hypothesis is especially convincing in a fine-scaled, densely connected network such as the one comprising V1, V2 and V3 in a quadrant of the visual cortex, where all regions are expected to be indirectly connected through a relatively small number of synapses. Bivariate models that – by definition – do not account for signal contributions from other regions were expected to show non-zero interaction measures between all pairs of ROIs. That being said, taking into consideration the data from other regions in the network increases the complexity of the computation (i.e., increased number of degrees of freedom) and the level of noise which enters into the computation of the functional connectivity measure. Accounting for a large number of regions present in the network can lead to the relationship between two nodes being obscured by blending with the noise contained within the signals (Bright and Murphy, 2015). Given our results, it is clear that bivariate models are incapable of differentiating between direct and indirect connections in a small-scale network such as within a single quadrant of the visual cortex unless the LPC is regressed out. In contrast, some multivariate models are indeed capable of differentiating between direct and indirect connections in such a network.

The multivariate models are the better choices for predicting the defined expected network with common statistical methods, if the LPC is not regressed. PartialCorr, ICOV, and the BayesNet methods are the only multivariate models among those considered. In a small network, PartialCorr is a simple and straightforward regression model which is successful and reliable (Marrelec et al., 2006). For larger networks, PartialCorr is still a good option, though ICOV – a regularized version of PartialCorr – can offer improvement. The regularization reduces small interaction measures between minimally correlated regions, bringing the measure closer to zero, with the goal of increasing the sparsity of the estimated network (Friedman et al., 2008). This is achieved by an L1 graphical lasso regression (Tibshirani, 1996; Schmidt, 2006). The increased sparsity (or increased number of regions having connection strength ∼0) reflects greater conditional independence between the nodes in the network. Given that we wish to differentiate between direct and indirect connectivity, the effect of ICOV to decrease the density of connections is very well suited to the scale of network worked with here.

PartialCorr can only work under the condition that the number of nodes in the network is smaller than the number of time points available in a dataset. However, even if this condition is met, abundant time points allow for easier convergence of the data to the true result. Part of the problem with shorter time courses is the introduction of relatively large amounts of noise into the FC estimation through multiple regressions (more nodes in the network means more regressions). With longer time courses, the common trends across time between nodes are more robustly observable and thus can withstand more noise before they are obscured. ICOV was introduced in part as an improvement to PartialCorr, because the sparsity condition makes the noise introduced through regression less impactful. Another strategy to overcome the need for long time courses in network analyses with many nodes is to concatenate time courses obtained in multiple sessions from the same subject (for example, as was done in Dawson et al., 2013), or even time courses from different subjects (as was done in Tian et al., 2013).

Choosing a method that favors sparsity is one option for limiting the number of connections in densely connected networks. Another option for modifying the density of the network prediction would be to do so via density-based thresholding. Model choice, as well as number of nodes in the network or the number of data points, can indeed impact the estimation of density of the network. However, that in the current study we assume that we have no knowledge of the network in general and, more specifically, on the true density of anatomical connections in the network. Instead, we are interested in finding accurate predictions of direct anatomical connections, and thus we prefer to limit density via appropriate modeling and not by arbitrary selection.

The BayesNet models are quite successful in eliminating false positives in the larger network (LPC not regressed), though this is at the expense of identifying the full set of true positives. They suffer when the LPC is regressed due to the presence of FPs, likely due to the appearance of spurious anti-correlations not accounted for by sign, and thus not readily distinguishable from positive connectivity. They also show optimal results with slightly more stringent thresholding than the FDR p-value threshold associated with a maximum FPR of 0.05 (i.e. p1) (e.g. p1×10^-6^ or less, see Figure 4 and Table 2, column 3) when the network is small and less information is taken into account (particularly when the LPC is not regressed). These models use a Bayesian approach that seeks to identify a parent subset of nodes within the system which are activated before the nodes that are being assessed for connectivity. More specifically, PC (“Peter and Clark”; Meek, 1995) is a pattern search which assumes that the network of study is acyclic (though not strictly) and does not consider the impact of input by nodes outside of the network (Scheines et al., 1996). Beginning with a complete undirected graph, the algorithm tests for adjacencies (i.e. “parent” or “child” relationships, or connectivity) between nodes, and then removes any such adjacencies (Spirtes et al., 1993). GES (Chickering, 2002) is a score-based search algorithm which makes the same assumptions as PC. The network connections are added or removed based on the existence of parent or descendant nodes in the undirected graph. Then the new graph is scored using the Bayesian Information Criterion (BIC), and the configuration that optimizes this score is the network predicted by the model. The BIC score increases when an edge is added to the graph if this edge eliminates an independence constraint between nodes in the network (Chickering, 2002). Alternatively, the BIC will decrease if an edge is added, and it does not eliminate such a constraint. Thus, PC and GES are well equipped, by design, to seek out only direct connections, independent of influence from any other network nodes, though they seem to require as much information from the network of interest as possible in order to minimize FP results.

FullCorr and Kappa/Kappa075 are the successful bivariate models in our analyses when the LPC is regressed. Kappa aims to identify the joint activation of a pair of brain voxels using a multinomial likelihood with a Dirichlet prior distribution, within the context of a Bernouilli Bayesian model. It is calculated using the probabilities of activation of two nodes as well as the probabilities of each node given the other (Patel et al., 2006). These probabilities are calculated based on binarized data. The data is binarized such that any value in the normalized time-course which is less than 0.1 is set to 0, and anything at or above is set to 1 (Kappa). Here, we also binarize the data at a 0.75 threshold (Kappa075). FullCorr is Pearson’s linear correlation, which utilizes the covariance between two time-courses to assess a relationship. Given that these models are bivariate – only considering two ROI time-courses at a time – the values tend to be positive, reflecting relationships that are both direct and indirect. With the regression of the LPC, we account for much of the time courses’ covariance that is due to indirect connectivity, and we then end up with a distribution of scaled-down “direct” connectivity measures with values closer to zero. Using LPC regression, FullCorr and Kappa manage to perform better than PartialCorr and ICOV. This is possibly due to applying only a single regression of the LPC in FullCorr and Kappaa, thus introducing less noise into the model than the noise introduced by multiple regressions, as done in PartialCorr and ICOV.

### Statistical approach

The capacity of some of the models to avoid unexpected connections improves with additional thresholding (beyond the FDR p-value threshold associated with a maximum FPR of 0.05). The difficulty with such an approach is defining in advance what the threshold should be. The thresholds that we can identify as optimal in the tested network are identifiable only because we know which connections are expected and which are not. To avoid arbitrarily setting the threshold, we have previously proposed using data from a known network to establish a threshold based on the false-positive distribution in that known network, and to use this threshold to make inferences about related unknown networks (Dawson et al., 2013). This type of approach would be useful in analyses where it is possible to establish a related “ground-truth” network on a similar scale, which is not always feasible. Because of this limitation, it is important to identify reliable models that can be trusted to accurately predict the network at the standar threshold level (p < 0.05, before correcting for multiple comparisons) without prior information or assumptions. In addition, successful models identify direct connections and eliminate indirect connections over a wide range of threshold levels. ICOV_5 and PartialCorr show optimal network predictions at or near (∼p1×10^-2) the FDR p-value threshold in all analyses. In the 15-node network, PC and GES benefit from additional thresholding (∼p1×10^-6, LPC not regressed) in the task of eliminating false positive results. FullCorr and Kappa are always optimal at their FDR p-value threshold if the LPC is regressed. If the LPC is not regressed, these methods fail.

The main aim of our study is to search for models capable of identifying direct connections in an unknown densely connected network. To achieve this goal, we decided to only consider positive connectivity measures and omit any connections with negative mean interaction measure. We observed significant negative mean connectivity measures most often in the case of LPC regression, but also to a lesser extent for PartialCorr and ICOV without LPC regression. The connections that demonstrated negative values were almost always among the connections we have included in our set of unexpected connections. Our choice of only including positive inetractions supported minimizing false negative results while realizing the aim of identifying direct connections.

The negative interaction measures we see, occur most often when the LPC is regressed, and in PartialCorr and ICOV. The methodology of regression models such as partial correlation and ICOV bears some similarities to global signal regression (here accomplished via LPC regression), in that the multiple regressions that occur should account for the common fluctuations to all nodes considered. These methods are in fact alternatives to global signal regression, but importantly they do not produce an identical effect. This is especially true if there is additional information contained within the global signal that will not be part of the regressions in Partialcorr, as is the case in our study. Indeed, PartialCorr and ICOV without LPC regression achieve results that are the most comparable to those with the LPC regressed, demonstrating the similar effect that can be achieved using these models. But importantly, regressing the LPC improves results further by regressing out additional information that was not accounted for in the network’s nodes. This is likely because the LPC is based on all V1, V2, and V3 voxels, whereas the regressions done by PartialCorr and ICOV only contain information from the refined selection of voxels which are contained in the defined ROIs for that network. As for why these regressions lead to negative values, by regressing the LPC we remove a common signal from the time courses. This should reduce the correlation (and partial correlation if the information regressed in the global signal is not accounted for in its regressions). Thus, we can expect lower correlation, PartialCorr, and ICOV to some degree. For PartialCorr and ICOV that already have many values of nearly zero magnitude, this results in negative interaction measures.

Looking deeper at what these negative partial correlation/ICOV values might represent, is not straightforward to interpret. Consider two nodes, A and B, that have low or zero correlation. Once we regress out the timecourse from another node, C, for which the relationships with A and B are not zero, we remove the variance A and B share through the common effect they generate within C. This leads to a decrease in the correlation between A and B. For sufficiently small correlations to begin with, this results in negative relationships (Zhang et al., 2008; Epskamp and Fried, 2017). This effect will be stronger with more regressions. This explains the presence of negative partial correlations in our network, especially at the unexpected connections, which we a priori expect to have relatively low correlation. When we regress out the LPC, we eliminate even more shared variance, resulting in more negative partial correlations/ICOV values. Thus, we hypothesize that the negative interaction measures we find represent largely shared variance through common effects with other network nodes between two nodes which are not strongly connected, including our unexpected connections.

A final note regarding negative connections: the models which do not have the distinguishing feature of sign within the set of connectivity measures do not perform as well as those which do distinguish between positive and negative connectivity. Prime example of this are the BayesNet models, GES and PC, which show poorer results with LPC regression, a process that tends to capture more of the indirect connections for these models.

Another factor we considered with regard to the statistical approach is the degree and type of thresholding applied to determine the presence of a connection in the network. The reason our initial p-value threshold is based on an FPR of 0.05 is that there is no clear way to determine an alternate threshold without prior knowledge of the system. A good model performs well under this approach of standard thresholding. A good model also shows stable performance over a range of thresholds. Therefore, we tested the stability of the network prediction across thresholds. Garrison et al. (2015) addressed similar questions. They had evaluated the stability of various network measures computed over atlas-based ROIs from the whole brain over a range of absolute and proportional thresholds. The network measures they considered included characteristic path length, global efficiency, transitivity, and modularity along with node-level measures including clustering coefficient, local efficiency, degree, betweenness centrality, and participation coefficient. They found that applying proportional thresholds generated more stable measures than absolute thresholds.

In addition to testing the performance of the models under a range of statistical thresholds, we also tested them under a progression through the full range of network connection densities (100-0%, step size=4%). Upon visual inspection, the TP bars decrease with a concave down trend while the FP bars decrease with a concave up trend as the density decreases toward 0% (Figures 6, 7, 10, and 11). The FPs decrease more rapidly than the TPs. This effect is strongest in our successful models when the LPC is regressed. When the LPC is not regressed, MI, CohA, CohB, the GenSynch models, GES, and PC tend to show more of a linear decrease in FPs, with a slower rate of decrease compared to when the LCP is regressed. On inspection of the barplots, the stability of the density-based network predictions appears greater than the absolute threshold plots (i.e. less steep decline of TPs as thresholds become increasingly strict or density decreases). This, however, is largely a reflection of the range of the p-values for that network.

An issue with the density-based thresholding is that there is no consistent density range for optimal network prediction and network stability for any of the models for analyzing the range of networks under current research. Without prior knowledge of the investigated network, we cannot be confident that a certain threshold is appropriate. For the absolute thresholds, at or near the FDR threshold with a maximum FPR of 0.05 was reliably best for models such as PartialCorr and ICOV, and FullCorr, Kappa, PartialCorr and ICOV following LPC regression. We conclude that the stability of the network predictions across connection density-based thresholds is good if the appropriate density range is given based on prior knowledge of the investigated network. We also conclude that a significance level of 0.05 is a good standard to use for absolute statistical thresholding in the absence of prior knowledge of the system.

### Local Principal Component regression

While the major concern with the removal of the global signal is the introduction of spurious anti-correlations in the computed distribution (Murphy et al., 2009), our focus here is not the sign or scale of the individual correlations, but the identification of direct connections. Removal of a global signal results in decreased functional connectivity between regions, which could in fact be helpful in our study, potentially limiting artificially high connectivity due to indirect connections to below significance thresholding. This is especially true for bivariate models such as correlation and Kappa which do not use information from other nodes in order to differentiate between direct and indirect connectivity. We emphasize that our objective is to identify – and improve where possible – network modeling methods that differentiate direct and indirect connections. Therefore, although a carefully chosen global signal model which should not introduce spurious anti correlations is possible (e.g., Carbonell et al., 2011, 2014; He et al., 2012), we have decided to eliminate the spurious anti-correlations altogether by examining only positive connections in our analyses, with and without LPC regression. Examining the results of our analyses with LPC regression, our approach provides very good network predictions compared to expectations (Figures 5 and 9), further supporting the choice we made.

Another approach we could have taken with respect to regression of a GS, would be to compute the GS over the whole brain: in removing a truly “global” signal to take into account input from regions outside of V1, V2 and V3. This choice of GS could potentially contribute to eliminating connections being predicted due to common inputs specifically to two ROIs, from outside of the considered network, leading to fewer FP. However, we believe that if any such effects occur, they would be very minor. Input from higher visual areas or regions outside of the visual cortex are far less retinotopic than input from within the early visual cortex and are likely to have a similar effect on all regions in our network (Salin and Bullier, 1995). Any information gathered from outside of the network should already be captured in the LPC from within.

### Testing with a large sample size: Human Connectome Project data

The results of our analyses with data from 220 HCP subjects are very impressive. When the LPC is regressed, the results are nearly perfect and show zero FPs for FullCorr, Kappa, Kappa075, Partialcorr, and ICOV. It is important for us to have pursued these tests with a greater sample size and power considerations in order to validate our current study and to observe any shortcomings that we may have suffered given the smaller data set. The results with our data compare quite well with the results with HCP data, with the strongest models in the tests with our data remaining strong in the HCP analyses. The trends observed remain across performed tests. With the larger sample size, however, we see the successful models converging to the ground truth network with the LPC regressed and when statistical thresholding is used.

Importantly, we do not see this convergence happening with density-based thresholding. This is a somewhat trivial finding given the design of a connection density-based analysis. At 100% connection density, all TPs and FPs will be found, and at 0% no connectivity will be present in the network. Thus the optimal network prediction will always lie somewhere in the middle ranges of network density. The improvement possible for density-based thresholding with greater sample size is minor, in the form of a greater stability of TP connections (more gradual decline of green bars) and decreased stability of FP connections (steeper decline of red bars). Nonetheless, given that we aim to identify optimal modeling methods with no prior information on the analyzed network, even with large sample size the problem of determining the most appropriate connection density for the network remains.

In order to be sure that the improvement we saw in FullCorr, Partialcorr, ICOV, Kappa and Kappa075 was due to the greater sample size, and not due to differences in the data acquisition/preprocessing/quality, we ran the HCP analyses with only 6 randomly selected subjects. These analyses made it clear that the improvements observed were indeed due to greater sample size.

It is particularly encouraging to observe how closely the results with abundant, high-quality data match our set of ground truth connections. This is strong support for the methods we have used here as a possible means of approximating anatomical connectivity from RS-FC on a fine scale, something not yet easily achievable with other methods such as diffusion MRI tractography. Based on the results of our study with 6 subjects and the results using the HCP data, our recommended choices for approximating anatomical connectivity in a network study without a priori knowledge of the connectivity contained within from RS fMRI data are the following: 1) LPC regression is beneficial, and avoiding spurious anti-correlations by working with only the positive connectivity measures is a step that needs to be considered in the context of the specific study; 2) FullCorr, Kappa, ICOV, and PartialCorr are all capable of producing meaningful results in this context, though if LPC regression is not undertaken, Partialcorr or ICOV are better choices; 3) Statistical significance can be evaluated using p-value thresholding at a significance level of 0.05, with correction for multiple comparisons.

## Conclusion

We have implemented several network models with the goal of identifying direct connections based on resting-state fMRI data, with no prior information of the network. This is achieved by using common statistical significance thresholding at an FDR p-value threshold associated with a maximum FPR of 0.05. The network we chose for this study within the early visual cortex of humans is expected to be densely connected. One major issue with many models is the presence of false positives in the predicted networks when one is seeking only direct connections. False positives are especially problematic in fine-scaled, densely connected networks. We show that when using common statistical practices alone, in the absence of a “global signal” regression (in our case, the Local Principal Component, LPC), multivariate models are the only option for differentiating between direct and indirect connectivity in such a network. Partial correlation and Regularized Inverse Covariance (ICOV) are most reliable at predicting expected connections while not predicting unexpected connections. Without regressing the LPC, bivariate models such as correlation are not capable of producing useable network predictions even when high threshold levels are applied. Howeve, correlation and Kappa, both bivariate models, are top performers in tests following the LPC regression (top performances overall are in these tests). Even for the multivariate models, LPC regression results in network predictions closer to the ground truth. If density-based thresholding is used instead of absolute statistical thresholding, network predictions can closely resemble expectations for some models. However, in the majority of applications we do not have any prior knowledge on the investigated network, therefore there is no way to determine which network density is appropriate. Using a large sample size from Human Connectome Project data, we observe similar trends while achieving excellent prediction of direct connections with any of FullCorr, PartialCorr, Kappa, or ICOV applied following LPC regression. Importantly, with a large sample size, network predictions converge toward the ground truth if statistical thresholding is used, but they do not if connection density-based thresholding is used. For future study of small scale, densely connected, unknown brain networks, we recommend regression of a Local Principal Component signal. If this step is not done, it is advisable to use a multivariate model such as Partialcorr or ICOV. These recommendations will be helpful in predicting only direct connections between network nodes.

## Acknowledgements

We thank Lindsay Lewis and Janine Mendola for sharing part of the data we used for this manuscript, and Ilana Leppert for support with MRI physics. This work was supported by a grant from the Natural Sciences and Engineering Research Council of Canada (RGPIN-2025-07131) awarded to AS. DD was supported by a Ph.D. student fellowship from the Fonds de Recherche du Québec -Santé.

---

**Supplementary Fig. 1.**
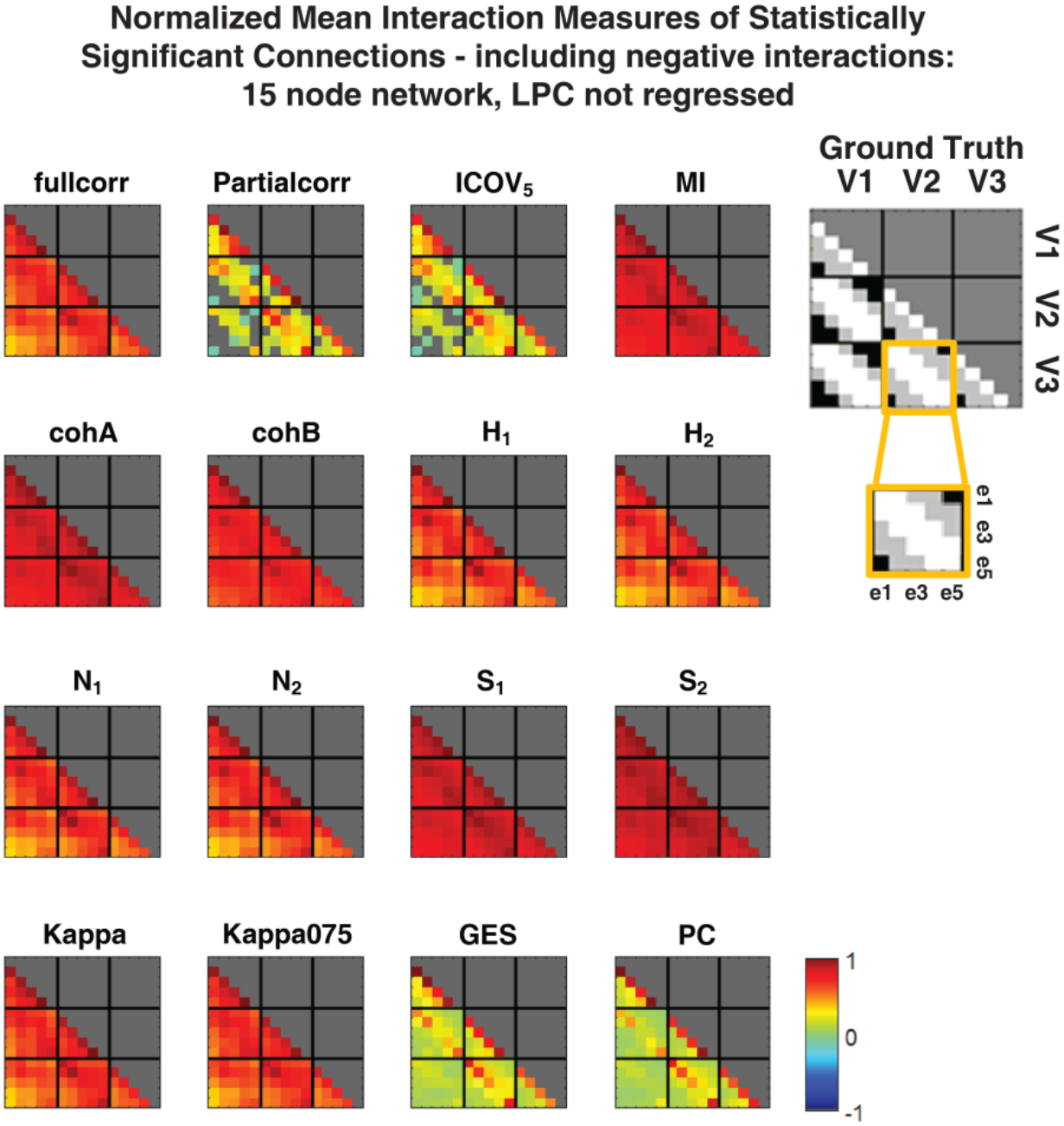
Normalized mean interaction measures of ROI pairs with statistically significant connectivity predicted by each model in the 15 node, quadrant network without the LPC regressed, **including negative interactions**. Presentation is as in Figure 3. See “Ground Truth” matrix on top right. Significance is based on the FDR p-value threshold.

**Supplementary Fig. 2.**
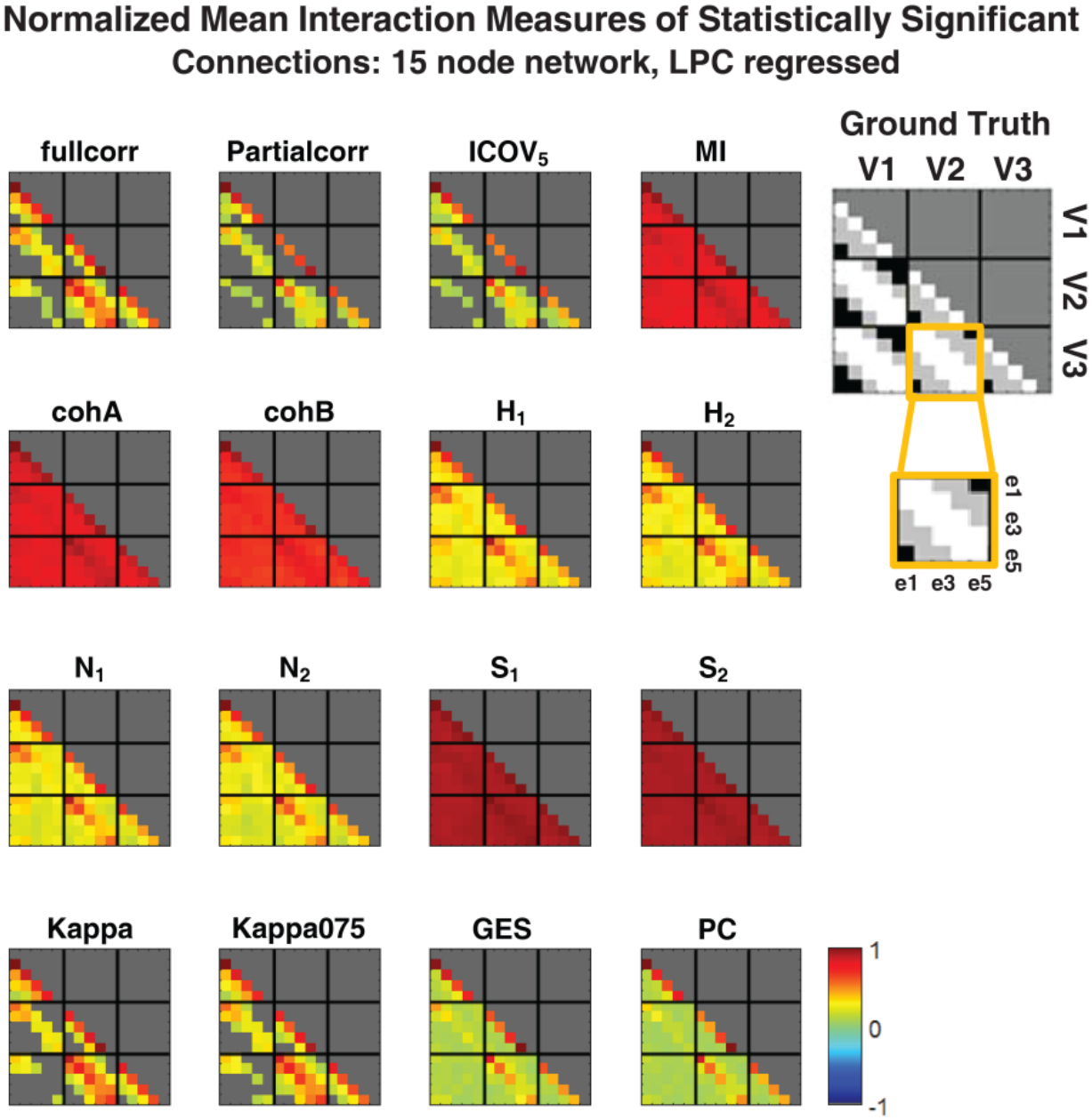
Normalized mean interaction measures of ROI pairs with statistically significant connectivity predicted by each model in the 15 node, quadrant network *with LPC regressed*. Presentation is as in Figure 3. See “Ground Truth” matrix on top right. Significance is based on the FDR p-value threshold.

**Supplementary Fig. 3.**
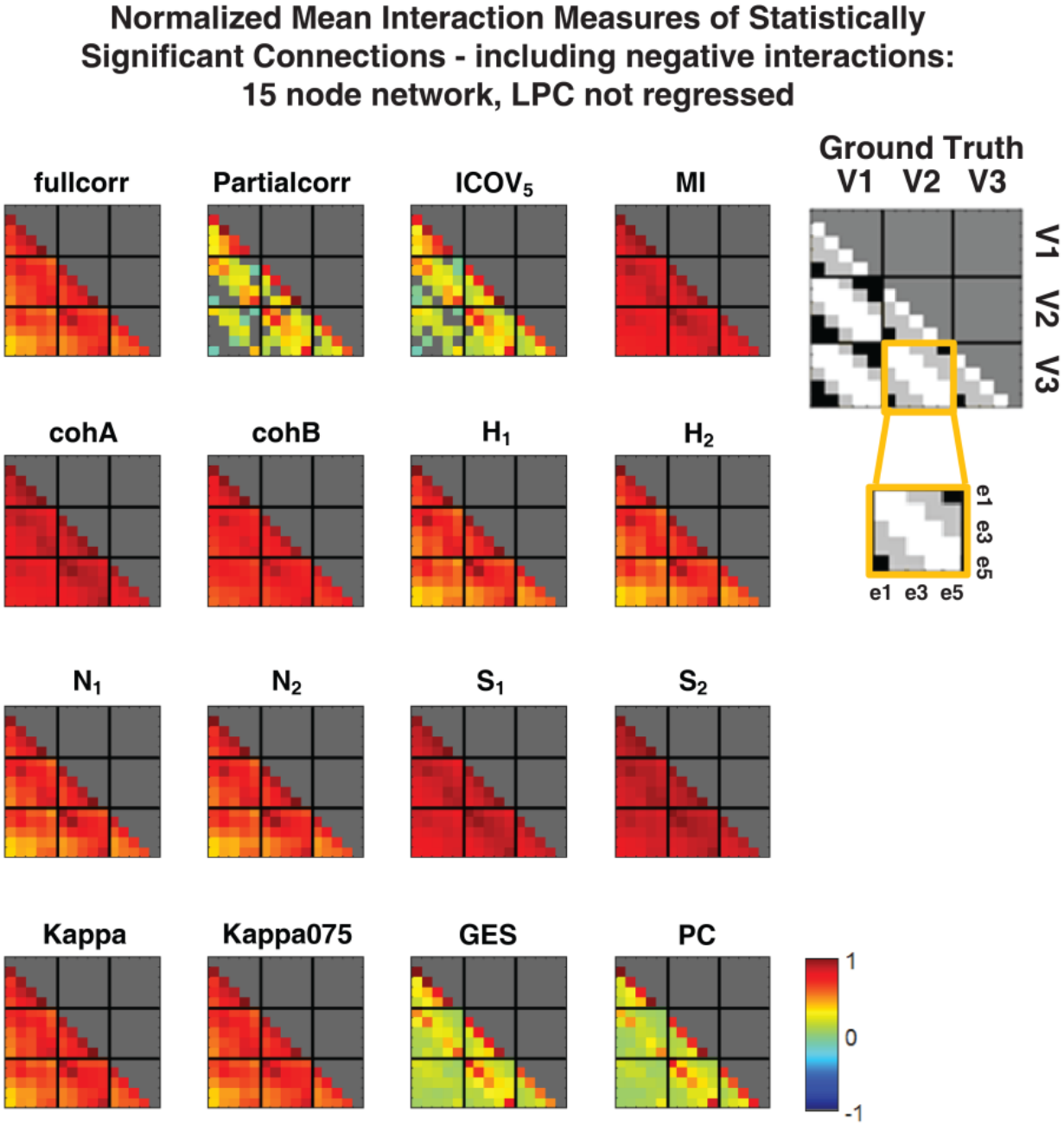
Normalized mean interaction measures of ROI pairs with statistically significant connectivity predicted by each model in the 15 node, quadrant network without the LPC regressed, **including negative interactions**. Presentation is as in Figure 3. See “Ground Truth” matrix on top right. Significance is based on the FDR p-value threshold.

**Supplementary Fig. 4.**
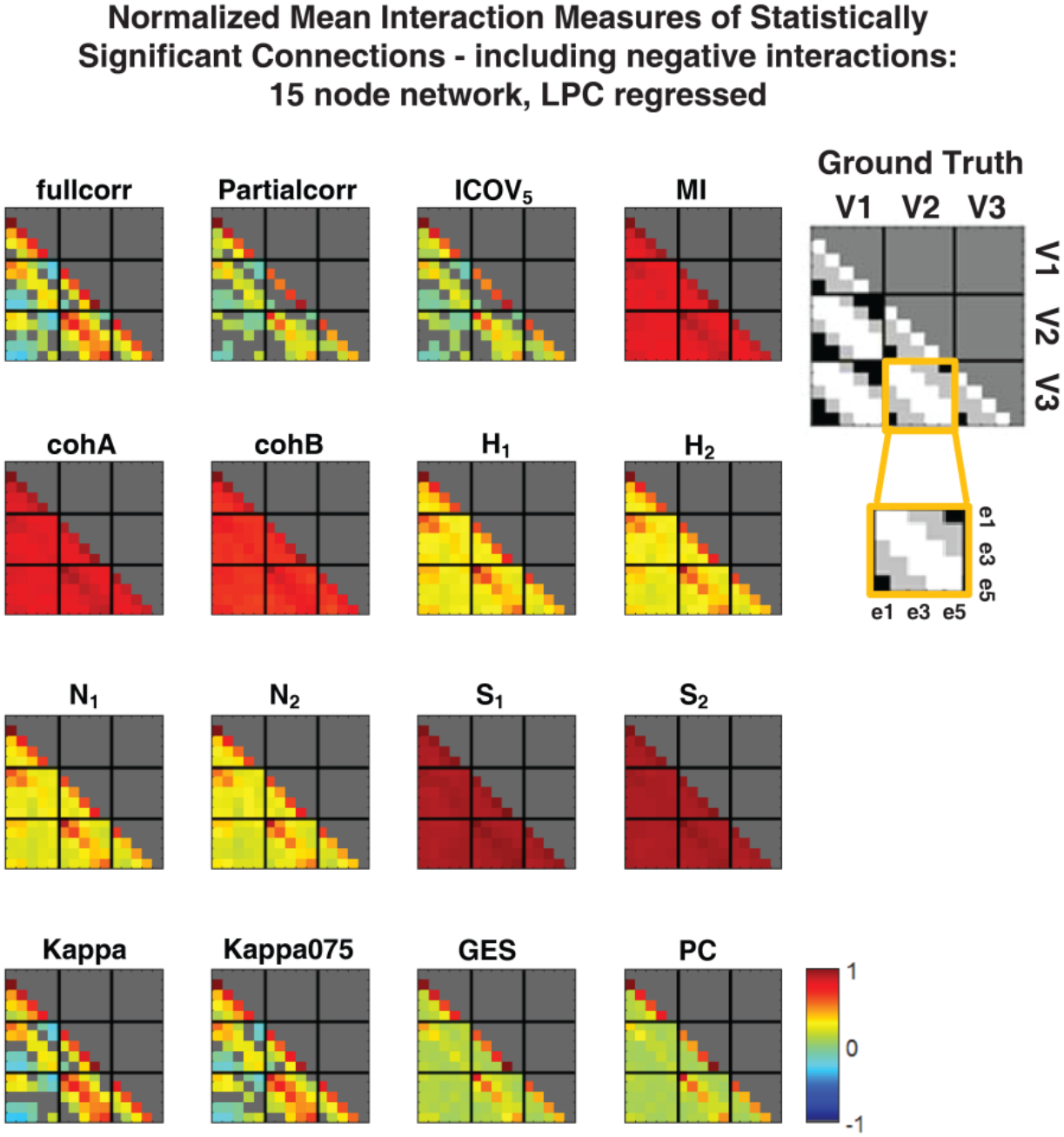
Normalized mean interaction measures of ROI pairs with statistically significant connectivity predicted by each model in the 15 node, quadrant network *with LPC regressed,* **including negative interactions**. Figure 3. See “Ground Truth” matrix on top right. Significance is based on the FDR p-value threshold.

